# SIX6OS1 couples synaptonemal complex assembly to crossover patterning in mammalian meiosis

**DOI:** 10.64898/2026.12.05.771548

**Authors:** Laura Gomez-H, Daniel Martín-Ruiz, Andrea Ortiz-Morales, Fernando Sánchez-Sáez, Gabriel Espinoza-Diaz, Jelle J. Biemans, Caroline Cazin, Raquel Sainz-Urruela, Miguel Pachon-Penalba, Natalia Felipe-Medina, Sara López-Tamargo, Manickam Gurusaran, Manuel Sánchez-Martín, Laia Marín-Gual, Xin Li, Dani Camerini-Otero, Aurora Ruiz-Herrera, Flor Pratto, Xose S. Puente, Owen R. Davies, Alberto M. Pendás, Elena Llano

## Abstract

Accurate chromosome segregation in meiosis requires coordinated homolog synapsis and crossover (CO) formation, yet how these processes are coupled in mammals remains poorly understood. Here, we show that the synaptonemal complex (SC) central-element protein SIX6OS1 acts as modular regulator of CO patterning and maturation in mouse meiosis. A knock-in model of the human recombination-associated rs1254319 variant shows that a single amino acid substitution in SIX6OS1 increases the number of MLH1-marked class I CO sites, weakens CO interference with no reproducible change in meiotic DSB hotspot usage and no detectable disruption of synapsis, placing its effect downstream of recombination initiation. By contrast, targeted disruption of the SIX6OS1 C-terminus preserves synapsis but causes a profound loss of chiasmata and severely impairs class I CO maturation, genetically uncoupling synapsis from CO formation. Further allelic refinement identifies a conserved C-terminal region as required for class I CO designation and essential for its maturation, whereas the N-terminal coiled-coil region is required for synapsis. SIX6OS1 C-terminal mutants closely resemble *Rnf212* deficiency cytologically and show broadly concordant transcriptomic outcomes, preserve HEIP1 loading, and impair RNF212/RNF212B accumulation on synapsed axes. Biochemically, the SIX6OS1 C-terminus forms cross-β fibrils *in vitro* and directly binds to RNF212/RNF212B in a stoichiometric complex, providing a physical link between the SC central element and pro-CO machinery. These findings identify SIX6OS1 as a modular interface that couples SC assembly to class I CO control in mammals.

**One-sentence summary:** SIX6OS1 C-terminal region fine-tunes CO patterning and uncouples synapsis from class I crossover maturation in mouse meiosis

## Introduction

Meiosis requires tight coordination between homologous recombination and chromosome structure/synapsis to ensure accurate homolog segregation and genetic diversity. During prophase I, SPO11-induced DSBs are repaired predominantly by homologous recombination, yielding non-crossovers and a limited number of COs that mature into chiasmata (*1*), the physical links essential for metaphase I segregation in most species (*2*). In parallel, homologs synapse via the synaptonemal complex (SC), a tripartite structure with lateral elements assembled along sister-chromatid axes and a central region composed in mammals of transverse filaments (SYCP1) and the five central-element proteins (SYCE1-3, TEX12 and SIX6OS1) that mediate full-length alignment (*3–6*). Despite detailed characterisation of these pathways, how global CO patterning – including CO interference-is coordinated with SC assembly and progression in mammals remains unclear (*2, 5, 7*).

The SC has traditionally been viewed as a structural scaffold that stabilises homolog pairing once recombination has been initiated. In mammals, mutations affecting SC assembly typically cause synapsis defects accompanied by recombination failure, complicating efforts to distinguish active roles in recombination control from permissive structural functions (*6, 8–11*). Nevertheless, functional evidence from fungi (*12*), plants(*13*) and worms(*14*) demonstrates that SC components can influence CO number, spacing and interference(*15*). In *C. elegans*, the C-terminal region of SYP-4, a likely orthologue of vertebrate SIX6OS1, can be disrupted without preventing SC assembly but is required for normal CO assurance and interference (*14, 16*).

In mammals, however, direct functional links between specific SC proteins and CO patterning remain limited. In humans, population-based genetic association studies have implicated SC components in the regulation of meiotic recombination, as genome-wide association analyses have identified single-nucleotide polymorphisms associated with inter-individual variation in genome-wide recombination rates, including variants mapping to *C14ORF39/SIX6OS1*(*17, 18*). SIX6OS1 localises to the SC central region and is required for proper synapsis and recombination progression in mice (*8*), yet its contribution to the quantitative control of recombination remains poorly defined. Notably, the rs1254319 missense polymorphism in SIX6OS1 (Phe/Leu at position 524) is associated with variation in human recombination rates (*17*) , suggesting that subtle structural variation within the SC can modulate CO control without overtly disrupting synapsis. These observations prompt several unresolved questions. First, can a naturally occurring variant in a structural SC protein causally alter genome-wide recombination rates in mammals, or might the observed association instead reflect linkage disequilibrium with variants acting through alternative mechanisms, such as regulatory effects? If the variant is causal, through which aspect of CO regulation-DSB usage, CO interference, or CO maturation-does this effect arise? Finally, are the functions of mammalian SIX6OS1 in synapsis and recombination genetically separable, and if so, how is its recombination-specific activity connected to the mammalian pro-CO machinery? Addressing these questions requires experimental systems that uncouple synapsis from downstream recombination events, an approach that has proven difficult for most SC components (*2, 6, 8, 19*). In this study, we have generated targeted mouse models to define how SIX6OS1 controls CO patterning. Using mice carrying the rs1254319 (p.Phe513Leu in the mouse) variant and targeted C-terminal mutations, we show that a single C-terminal residue of SIX6OS1 modulates genome-wide recombination by altering CO interference without a change in hotspot usage. Furthermore, we show that, unexpectedly, progressive disruption of its C-terminal region uncouples chromosome synapsis from CO maturation, revealing genetically separable roles for SIX6OS1 in SC assembly and in the recruitment and/or retention of pro-CO machinery.

## Results

### A SIX6OS1 p.Phe513Leu variant increases the number of class I CO-associated MLH1 foci without affecting synapsis in the mouse

The SIX6OS1 sequence contains an N-terminal α-helical coiled-coil region that binds SYCE1 and forms an essential structural component of the SC (Fig. 1A) (*20*). This is followed by a long sequence of hitherto unknown function that lacks predicted globular domains or coiled-coils, but contains important sequence features. The segment immediately downstream of the N-terminal coiled-coil (approximately 200 amino-acids; Fig. 1A) shows little evolutionary conservation and is proline-rich, consistent with it being a flexible linker. By contrast, the remaining approximately 120 amino-acids show patches of strong conservation, suggesting possible roles in non-globular structure or as protein-binding sites. Moreover, it includes unusual phenylalanine-rich motifs (phe-rich motifs; FxFxF, FxFxFxF and FxFF), which are conserved in SIX6OS1 orthologues (Fig. 1B), and also present in the C-terminal region of the distantly related SC proteins SYP-4 and SCEP3 in *C. elegans* and *A. thaliana*, respectively (*13, 14, 16, 21*).

**Figure 1.**
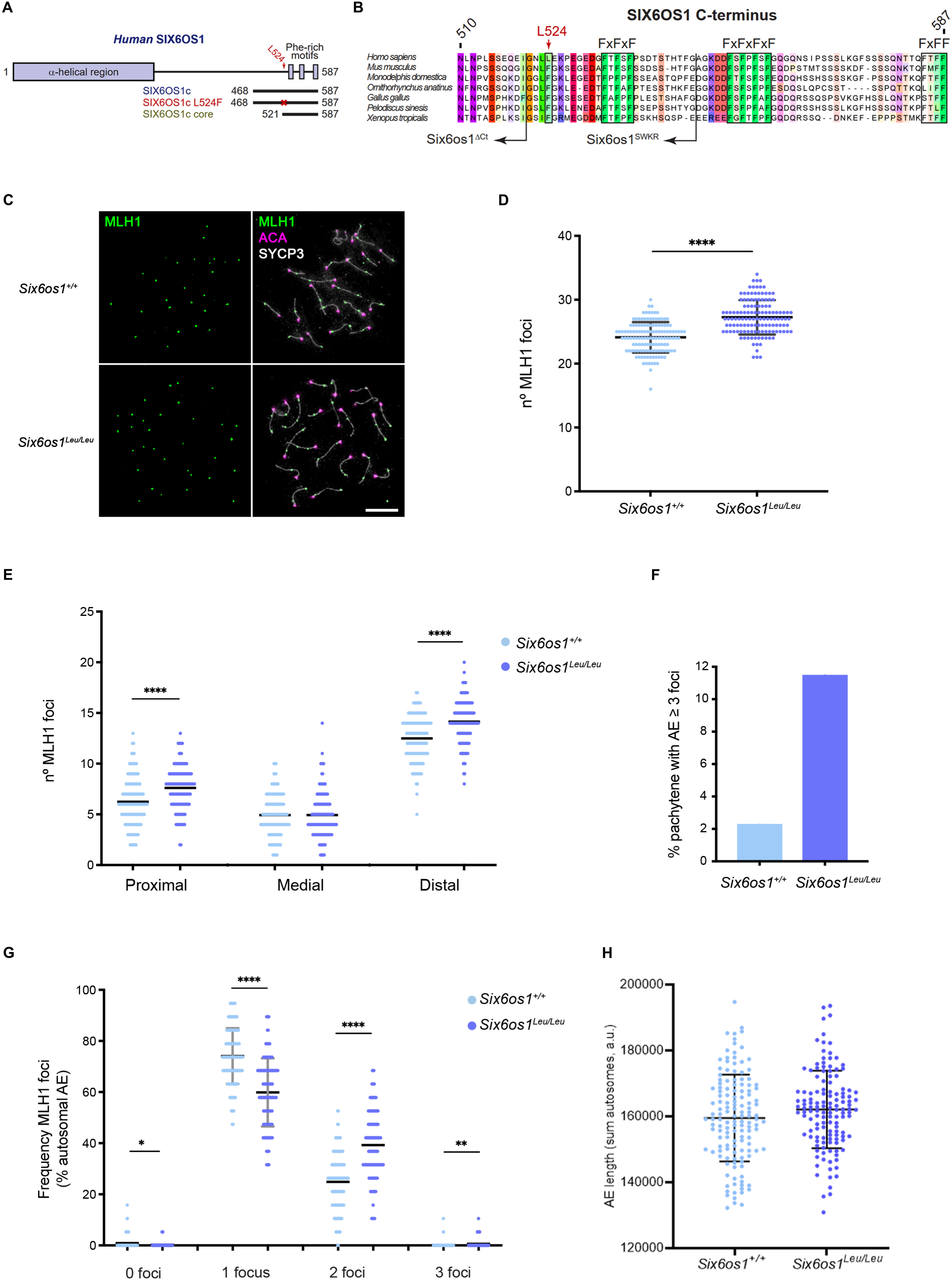
*Six6os1^Leu/Leu^* spermatocytes displayed a significant increase in the mean number of MLH1 foci. **A**, Schematic of the human SIX6OS1 sequence depicting its N-terminal a-helical region and long C-terminal region that contains three phenylalanine-rich motifs; the biochemical construct boundaries used in this study are indicated. **B,** Multiple sequence alignment of SIX6OS1’s C-terminal region, highlighting its conserved phenylalanine-rich motifs (FxFxF, FxFxFxF and FxFF). The human amino-acid L524, which is the site of the rs1254319 missense polymorphism (p.Leu524Phe), and the C-terminal boundaries of Six6os1-ΔCt and Six6os1-SWKR mouse allelic gene products are shown. **C**, Triple immunofluorescence staining of wild-type and *Six6os1^Leu/Leu^* pachytene spermatocytes with MLH1, ACA and SYCP3. MLH1 foci are present along autosomal SC and ACA at the centromeres. Scale bar, 10 μm. **D,** Quantification of the number of MLH1 foci from *Six6os1^+/+^* and *Six6os1^Leu/Leu^* spermatocytes. **E,** Quantification of MLH1 foci according to their position along the AE (proximal, medial or distal) with respect to the centromere in *Six6os1^+/+^* and *Six6os1^Leu/Leu^* spermatocytes. **F,** Plot showing the proportion of AEs per spermatocyte showing ≥ 3 foci. **G,** Quantification of the frequency of 0 – 3 MLH1 foci per autosomal AE in pachytene spermatocytes of *Six6os1^+/+^*and *Six6os1^Leu/Leu^*. **H,** Measurement of the length of the autosomal AE, depicted as the sum of the autosomal AE per nucleus, in pachytene. U-Mann Whitney analysis: * p<0.05; ** p<0.01; **** p<0.0001. Data were obtained from 3 independent mice per genotype, with at least 35 pachytene spermatocytes analysed per mouse

Human GWAS have associated the SIX6OS1 rs1254319 missense polymorphism (Phe/Leu at position 524) with inter-individual variation in genome-wide recombination rates (*17, 18*). This is located within the conserved latter portion of the C-terminal region, close to the Phe-rich motifs (Fig. 1B). Intriguingly, the human leucine residue at this site is conserved as phenylalanine in other vertebrate organisms, and the p.Leu524Phe variant is associated with increased rate of recombination in women, with no significant effect detected in men (*17*). However, it remains unknown whether this variant is causally responsible and how it acts mechanistically. To test its functional impact *in vivo*, we used CRISPR/Cas9 to introduce the humanising substitution at the homologous mouse residue, converting the variant mouse Phe513 to Leu to mimic the alternative human state at the orthologous polymorphic site (human Phe/Leu524), and generated knock-in animals (*Six6os1^Leu/Leu^*) (fig. S1). *Six6os1^Leu/Leu^* mice were viable and fertile and showed no overt somatic abnormalities or differences in SIX6OS1 expression (fig. S2a-b). Spermatocyte chromosome spreads showed normal chromosomal loading of early recombination proteins (fig. S3). Pachytene spreads also revealed normal homolog synapsis in *Six6os1^Leu/Leu^* males, as assessed by co-immunostaining of SYCP3 with SYCP1 or SIX6OS1, with no detectable differences in SC continuity, total axis length or the distribution of meiotic prophase I stages compared with wild-type littermates (*Six6os1^+/+^*) (fig. S1 and fig. S2d). Thus, the p.Phe513Leu substitution does not measurably perturb SC assembly or axis morphology under our conditions.

To quantify the effect of the genetic variant on the number of MLH1-marked class I CO sites, we scored MLH1 foci along synapsed autosomal bivalents in pachytene spermatocytes (*22*) (Fig. 1C). Whereas p.Leu524Phe shows no significant association with recombination rate in human males, *Six6os1^Leu/Leu^* spermatocytes displayed a significant increase in the mean number of MLH1 foci per nucleus relative to wild type (Fig. 1D). The increase was distributed along the axis, with more MLH1 foci in the proximal and distal regions of the AE (Fig. 1E), while the relative positions of the foci along the SC were comparable between genotypes (fig. S4a). Instead, the main difference between genotypes was a higher proportion of autosomes carrying three or more MLH1 foci in *Six6os1^Leu/Leu^* spermatocytes, whereas the fraction with one focus decreased correspondingly (Fig. 1E-G). Consistent with an increase in class I CO-designated sites, the numbers of HEI10 and RNF212B foci were also increased at mid pachynema (fig. S5).

Taken together, these observations indicate that the reciprocal mouse p.Phe513Leu substitution at the orthologous rs1254319 SIX6OS1 residue increases the number of MLH1-marked class I CO sites per bivalent without altering bulk SC length or gross synapsis (Fig. 1H).

CO formation is not a stochastic consequence of DSB repair but a highly regulated process. This includes PRDM9-designed recombination hotspots (*23*), and the selective maturation of a subset of recombination intermediates into COs via pro-CO factors and CO interference (COi), which ensures non-random CO spacing, limiting their number and distribution along chromosomes(*24*) (*25*). To assess whether this increase in MLH1-marked sites reflects altered interference, we analysed the spacing of MLH1 foci along autosomal SCs using a gamma interference model (*26*). Inter-focus distances normalised to SC length were well described by the gamma interference model and the fitted shape parameter (ν), which reflects interference strength, was reduced in *Six6os1^Leu/Leu^* spermatocytes compared with wild type (fig. S4). This pattern is consistent with weakened interference between MLH1-marked class I CO sites in the *Six6os1^Leu/Leu^* mice, providing a plausible explanation for the excess of bivalents carrying three or more MLH1 foci.

To determine whether recombination initiation is altered in the *Six6os1^Leu/Leu^* mouse, we mapped meiotic recombination sites genome-wide by sequencing DMC1-bound ssDNA (SSDS (*27, 28*) (Fig. 2)) in three *Six6os1^Leu/Leu^* and three WT mice (table S1). Overall, hotspot locations were largely conserved between genotypes (Fig. 2A,B): 94% of the 10,739 hotspots detected in at least one WT animal were also detected in at least one Six6os1Leu/Leu animal. The additional hotspots correspond either to weak PRDM9-dependent sites (7091 of 11,486 *Six6os1^Leu/Leu^* hotspots) or to default hotspots, defined as DSB sites that form independently of PRDM9 (3,573; 31%, compared with 9% of hotspots shared between genotypes; Fig. 2B). Default hotspots have been described in multiple mouse strains and are typically weak, representing ∼2% of total hotspots (*29*). However, the increase in default hotspot detection in *Six6os1^Leu/Leu^* was driven by a single replicate (Fig. 2C, left). The mice analyzed here are maintained on a mixed CBA/B6 genetic background, which may contribute to the variation between animals. We therefore quantified the SSDS signal at each hotspot class instead of relying on hotspot calls. By this measure, even WT mice showed more use of the default pathway than reported for fully inbred strains (4-7% of DMC1-SSDS signal; Fig. 2C,D). The fraction of signal at default hotspots was higher on average in *Six6os1^Leu/Leu^* (8.3% vs 5.5% in WT), but the difference was not significant (Welch’s t-test, P = 0.275) and varied between animals: it was elevated in one *Six6os1^Leu/Leu^* animal (12%), whereas the other two (6–7%) fell within the WT range (Fig. 2D). DMC1-SSDS signal reflects both DSB formation and the lifetime of DMC1-bound recombination intermediates, so it cannot by itself distinguish the two. However, the loading dynamics of recombination proteins were unaltered (fig. S3), and we found no reproducible change in hotspot usage. Together, these data do not support a change in DSB formation in *Six6os1^Leu/Leu^* mice.

**Figure 2.**
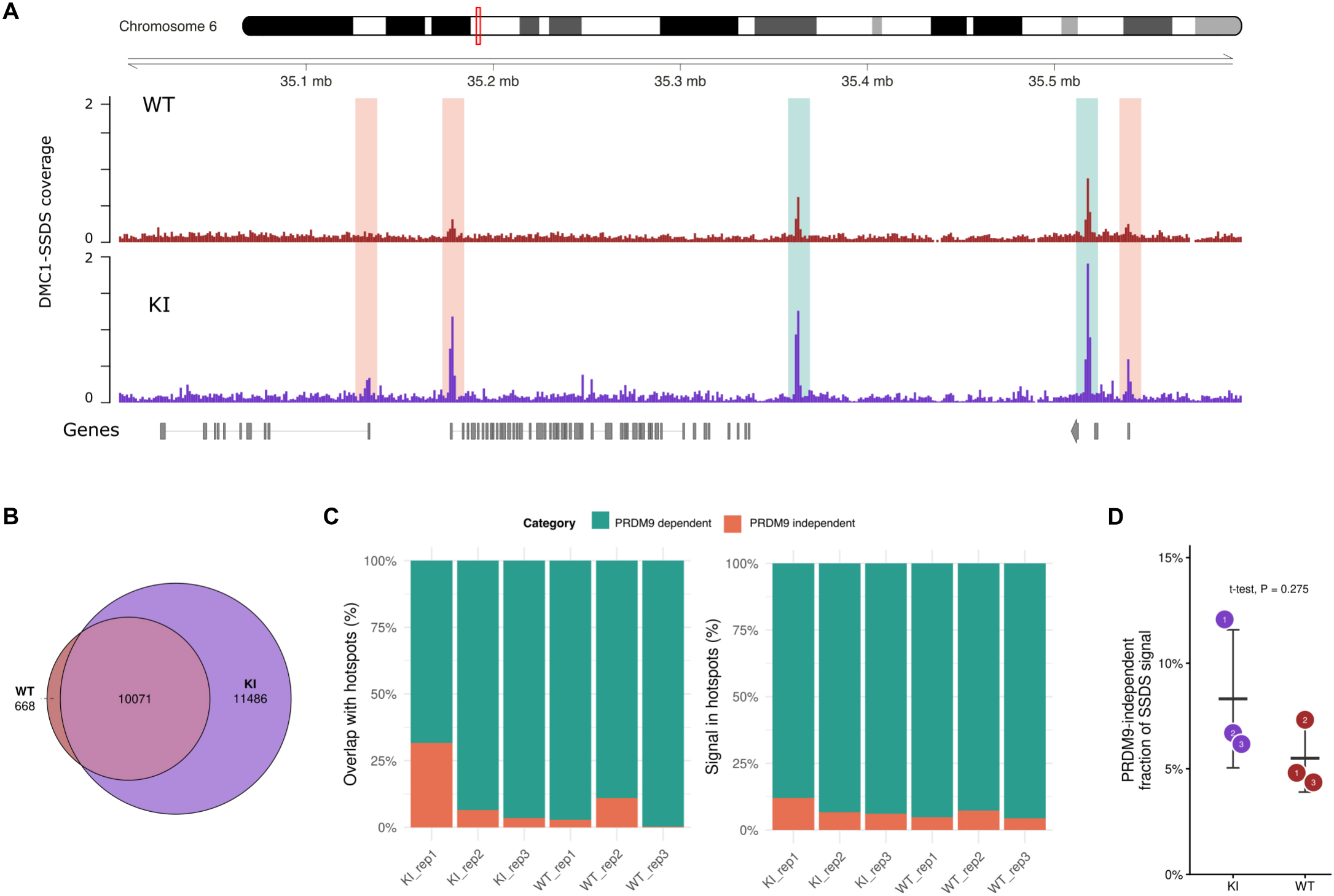
Genome wide mapping of meiotic DSBs by DMC1-bound ssDNA. **A,** Genome browser view of a representative region on chromosome 6 showing DMC1-SSDS signal in WT (red) and Six6os1 KI (purple). Teal boxes indicate PRDM9-defined hotspots, and orange boxes denote “default” hotspots. Most hotspots are shared; however, additional weak hotspots, including default sites, are detectable in the KI. Gene annotations are shown below. **B,** Venn diagram showing overlap of the union sets of hotspots called in three WT and three KI animals. Nearly all hotspots detected in WT (94%) are also present in the KI, whereas the KI exhibits additional hotspots not called in WT. Numbers indicate hotspots unique to each genotype and shared between genotypes. **C,** Fraction of peaks (left) and of SSDS signal (right) overlapping PRDM9-dependent (teal) and “default” (PRDM9-independent, orange) hotspot maps, shown for each animal. The increase in default hotspots detected in the KI is driven by a single animal. **D,** Fraction of SSDS signal at default hotspots in each animal. Dots represent individual animals (numbers indicate replicates); bars show mean ± SD. The fraction is not significantly different between genotypes (Welch’s t-test, P = 0.27, n = 3 per genotype).

### A C-terminal truncation of SIX6OS1 largely preserves SC assembly but severely impairs CO formation

To gain further insight into the functional domain surrounding the Phe513 residue, we generated a CRISPR/Cas9 allele deleting part of the last exon of mouse *Six6os1* that encodes this region. PCR genotyping and sequencing confirmed the intended genomic deletion, which was stably transmitted through the germline. Homozygous males and females were sterile. RT-PCR analysis of *Six6os1* transcripts revealed activation of a cryptic exon within intron 17, producing a frameshifted mRNA that replaces the normal C-terminal segment encoded by exon 18 with a novel C-terminal tail (*Six6os1^ΔCt/ΔCt^*). The resulting truncated SIX6OS1 protein contains 28 ectopic residues in place of the natural C-terminus of the protein (65 amino-acids), removing most of the conserved sequence, including the three Phe-rich motifs (Fig. 1A,B; fig. S6).

Cytological analysis showed that, in contrast to the pachytene arrest and complete failure of synapsis observed in *Six6os1^-/-^* mutants lacking the SC central element, *Six6os1^ΔCt/ΔCt^* spermatocytes largely preserved autosomal synapsis (Fig. 3). Co-immunostaining for SYCP3 and SYCP1 revealed continuous SCs along autosomes, and the truncated SIX6OS1 protein localised along the central region (Fig. 3A). In the predominant class of well-spread pachytene-like cells, 19 autosomal SCs with apparently length-matched axes were observed, without extensive unequal-length pairing, partner switching, branched SC configurations or irregular SYCP1 tracks. Western blotting and quantitative immunofluorescence further showed that its abundance was comparable to wild type (Fig. 3A and fig. S2a and S2c).

**Figure 3.**
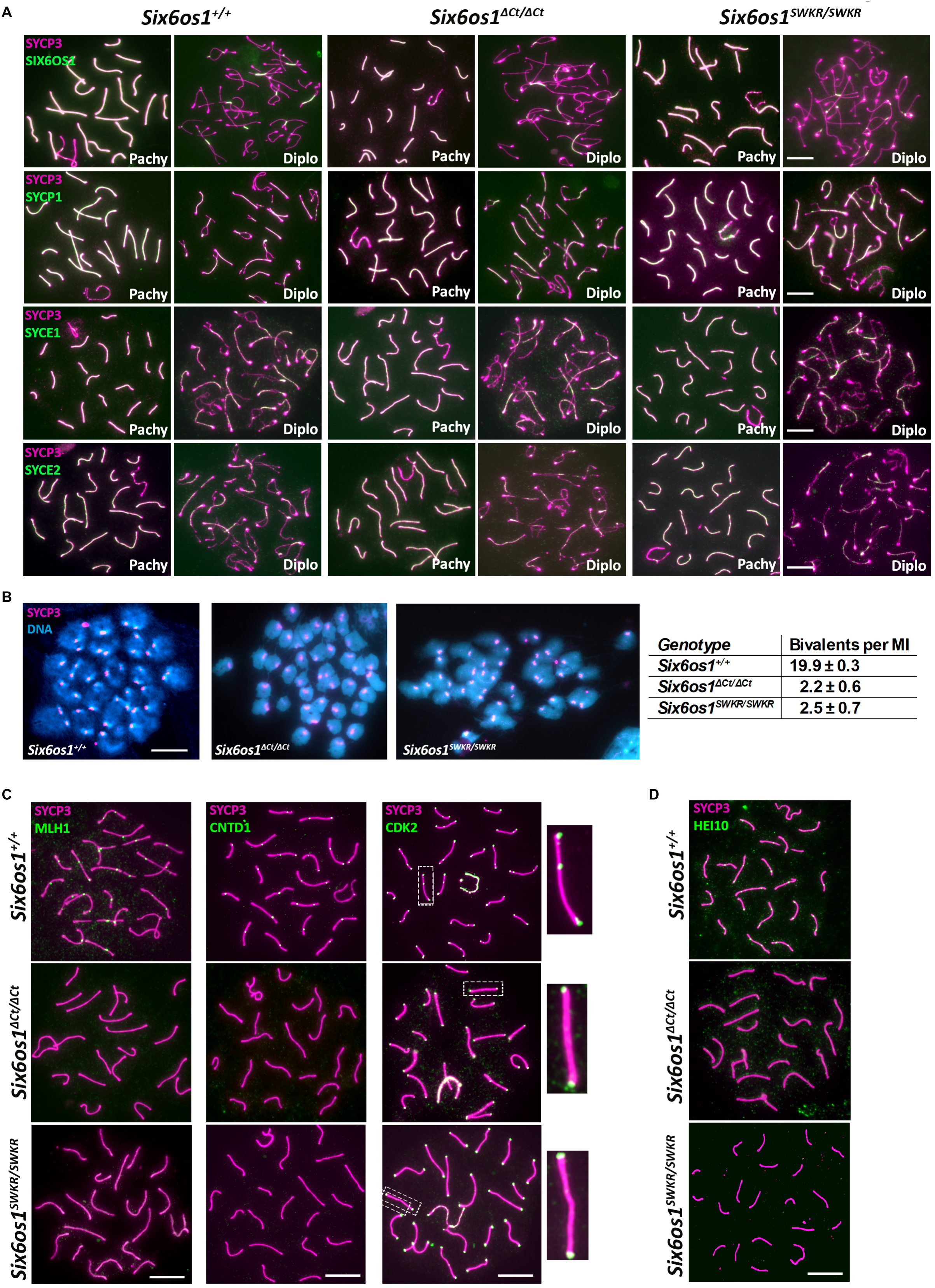
Cytological analysis of *Six6os1* mutant spermatocytes. **A** Co-labelling of SYCP3 and SIX6OS1, SYCP1, SYCE1 or SYCE2 in *Six6os1^+/+^, Six6os1^ΔCt/ΔCt^, Six6os1^SWKR/SWKR^* spermatocytes at pachynema and diplonema. All genotypes show largely preserved autosomal synapsis and desynapsis, with correct loading of central element components (SIX6OS1, SYCP1, SYCE1, SYCE2) along the synapsed axes. **B,** Metaphase I cells from chromosome spreads stained with SYCP3 and DAPI, show the presence of univalents (*Six6os1^ΔCt/ΔCt^, Six6os1^SWKR/SWKR^*) in comparison with all bivalents (*Six6os1^+/+^*) (leftt). Bivalent counts per metaphase I cell for each genotype are shown in the table on the right. **C,** Double immunolabelling of SYCP3 with MLH1, CNTD1 and CDK2 in *Six6os1^+/+^, Six6os1^ΔCt/ΔCt^* and *Six6os1^SWKR/SWKR^* mouse spermatocytes. Right magnified panels show the presence (up) and absence (middle and low) of an interstitial CDK2 foci at a CO. **D,** Double immunolabelling of SYCP3 with HEI10 in *Six6os1^+/+^, Six6os1^ΔCt/ΔCt^* and *Six6os1^SWKR/SWKR^* mouse spermatocytes. Bar in all panels, 10 μm. All experiments have been carried out in at least 3 mice and at least 15 cells per mouse per stage.

In addition, the central element proteins SYCE1 and SYCE2 were also properly localised along synapsed axes, supporting the assembly of an apparently intact SC central region (Fig. 3A). Progression through prophase I and the distribution of prophase I stages appeared grossly normal (fig. S2d); however, diakinesis and metaphase I chromosome spreads showed a profound loss of chiasmata in *Six6os1^ΔCt/ΔCt^* spermatocytes, with predominantly univalent chromosomes and only rare residual bivalents, leading to a metaphase I arrest (Fig. 3B and the corresponding quantification). Thus, class I CO maturation is severely compromised despite the persistence of a small number of residual bivalents.

These observations indicate that the C terminus of SIX6OS1 is dispensable for SC assembly but essential for efficient formation of the chiasmata required for homolog segregation, supporting a specific functional role for its distal C-terminal region in CO maturation.

Given the severe CO defect and metaphase I arrest, we examined successive stages of meiotic recombination to determine when the defect first became apparent. Chromosomal loading of the early recombination factors DMC1, RAD51 and BRME1 was comparable to controls (fig. S7), arguing against a primary defect at the early stages of meiotic recombination. We next analysed axis-associated pro-CO factors from late zygonema onwards. TEX11, MSH4 and RPA formed foci along synapsed axes in *Six6os1^ΔCt/ΔCt^* spermatocytes but were markedly reduced compared with controls, indicating that the detectable defect emerges at a later stage of recombination progression (Fig. 4).

**Figure 4.**
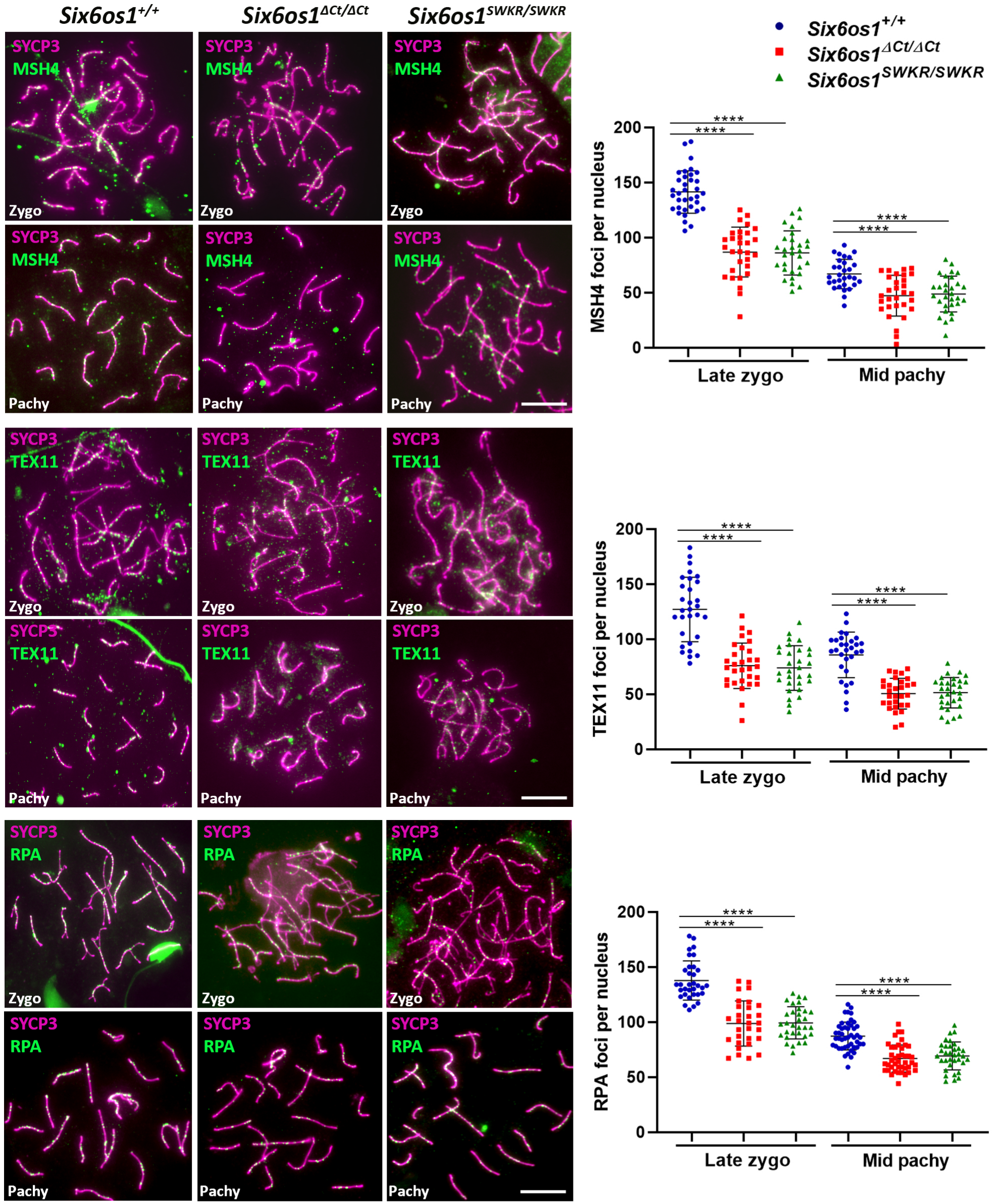
Localization of pro-CO factors is decreased in *Six6os1^ΔCt/ΔCt^, Six6os1^SWKR/SWKR^* spermatocytes. Double immunolabelling of SYCP3 and MSH4, TEX11, or RPA. In late zygonema and mid pachynema, foci were significantly reduced in *Six6os1^ΔCt/ΔCt^* and *Six6os1^SWKR/SWKR^* in comparison with the wild type control. Plots in the right of the panels represent the quantification of the values. Two-tailed Welch’s t-test analysis: ****p<0.0001. Bar in all panels, 10 μm. All experiments have been carried out in at least 3 mice and 10 cells per mouse per stage. See staging criteria in Methods section.

To monitor CO designation and maturation more directly, we analysed the chromosomal distribution of key class I CO-associated proteins: the cyclin-dependent kinase-2 CDK 2(*30*), MLH1 (*31*), the E3 ligase HEI10 (*32, 33*) and the cyclin-related factor CNTD1(*25*). In wild-type pachytene spermatocytes, these proteins formed the expected discrete foci along autosomal SCs (typically 1–2 foci per bivalent for MLH1, CDK2 and CNTD1), with additional CDK2 foci at telomeres that are not linked to DSB repair (Fig. 3C). By contrast, *Six6os1^ΔCt/ΔCt^* spermatocytes lacked axis-associated CDK2, MLH1, HEI10 and CNTD1 foci at pachynema, while telomere-associated CDK2 foci were retained (Fig. 3C, D). Thus, the SIX6OS1 C-terminal truncation prevents the accumulation of all major class I CO markers along synapsed chromosomes, despite normal telomeric CDK2 localisation and preserved SC assembly.

To further define the contribution of the C-terminal region to the CO-promoting function of SIX6OS1, we generated a more restricted mutant by introducing a frameshift mutation in the last exon (fig. S8). This removed only the last 39 amino-acids of the protein, so retained the Phe513 site and first Phe-rich motif, whilst deleting the latter two Phe-rich motifs (Fig. 1A,B). RT–PCR sequencing of the *Six6os1* transcript confirmed a single guanine insertion at nucleotide 1605 (c.1605_1605insG), resulting in a frameshift predicted to introduce a premature stop codon, replacing the native C-terminus with a truncated sequence (fig. S8c). The resulting truncated allele, designated SIX6OS1-SWKR based on its novel C terminal sequence (fig. S8d), was stably transmitted through the germline.

Similar to *Six6os1^ΔCt/ΔCt^*, homozygous *Six6os1^SWKR/SWKR^* mice were recovered at mendelian ratios and were infertile in both sexes, with reduced testis size (fig. S8e). Cytological analysis of *Six6os1^SWKR/SWKR^* spermatocytes revealed normal loading of early meiotic recombination factors (fig. S7), normal progression through prophase I and largely preserved autosomal synapsis, with proper loading of SC central element proteins (Fig. 3A and fig. S2d), together with reduced labelling of pro-CO factors (Fig. 4) and failure to accumulate CO-associated proteins (Fig. 3), despite SIX6OS1 expression levels being comparable to wild type (fig S2a and S2c). These defects resulted in meiotic arrest at metaphase I with predominantly univalent homologs and only rare residual bivalents, closely resembling the phenotype of *Six6os1^ΔCt/ΔCt^* mice (Fig. 3 and corresponding quantification).

It is interesting to note that these meiotic phenotypes closely resemble those of mice lacking key CO designation and maturation cofactors RNF212 and RNF212B which also display autosomal synapsis, reduced labelling of pro-CO factors, loss of CO markers and predominantly univalent chromosomes at diakinesis/metaphase I (*34–36*).

Single-cell RNA sequencing (scRNA-seq) on whole testis from both *Rnf212^-/-^* and *Six6os1^ΔCt/ΔCt^* mutant mice, as well as wild-type mice, revealed that testes from wild-type mice contained all the characteristic developmental cell populations of spermatogenesis (fig. S9). However, both *Rnf212^-/-^* and *Six6os1^ΔCt/ΔCt^* displayed a similar distribution of germ cell populations (Fig. 5A), with both mutants exhibiting a marked enrichment of spermatocytes at metaphase I, consistent with meiotic prophase I progression followed by metaphase I arrest, while showing absence of post-meiotic germ cell populations compared to wild-type controls (fig. S9c). Analysis of the differentiation trajectories of germ cell populations using Palantir pseudotime revealed that both mutants did not reach the end of the pseudotime when compared to wild-type animals. Both *Rnf212^-/-^* and *Six6os1^ΔCt/ΔCt^* ended at a similar differentiation stage (fig. S9), reaching metaphase I/II, and were closely related developmental end points (Fig. 5A). In fact, differential gene expression analysis across the MI unified cell-type clusters revealed a broad concordance in transcriptomic signatures between *Rnf212^-/-^* and *Six6os1^ΔCt/ΔCt^* mutants, with both displaying very similar patterns of gene dysregulation when compared to the same cell clusters from wild-type animals (Fig. 5B). Together, this convergence of phenotypic and transcriptomic outcomes supports broadly similar consequences for spermatogenic progression in the two mutants, while not by itself establishing that the two mutations act through an identical molecular mechanism.

**Figure 5.**
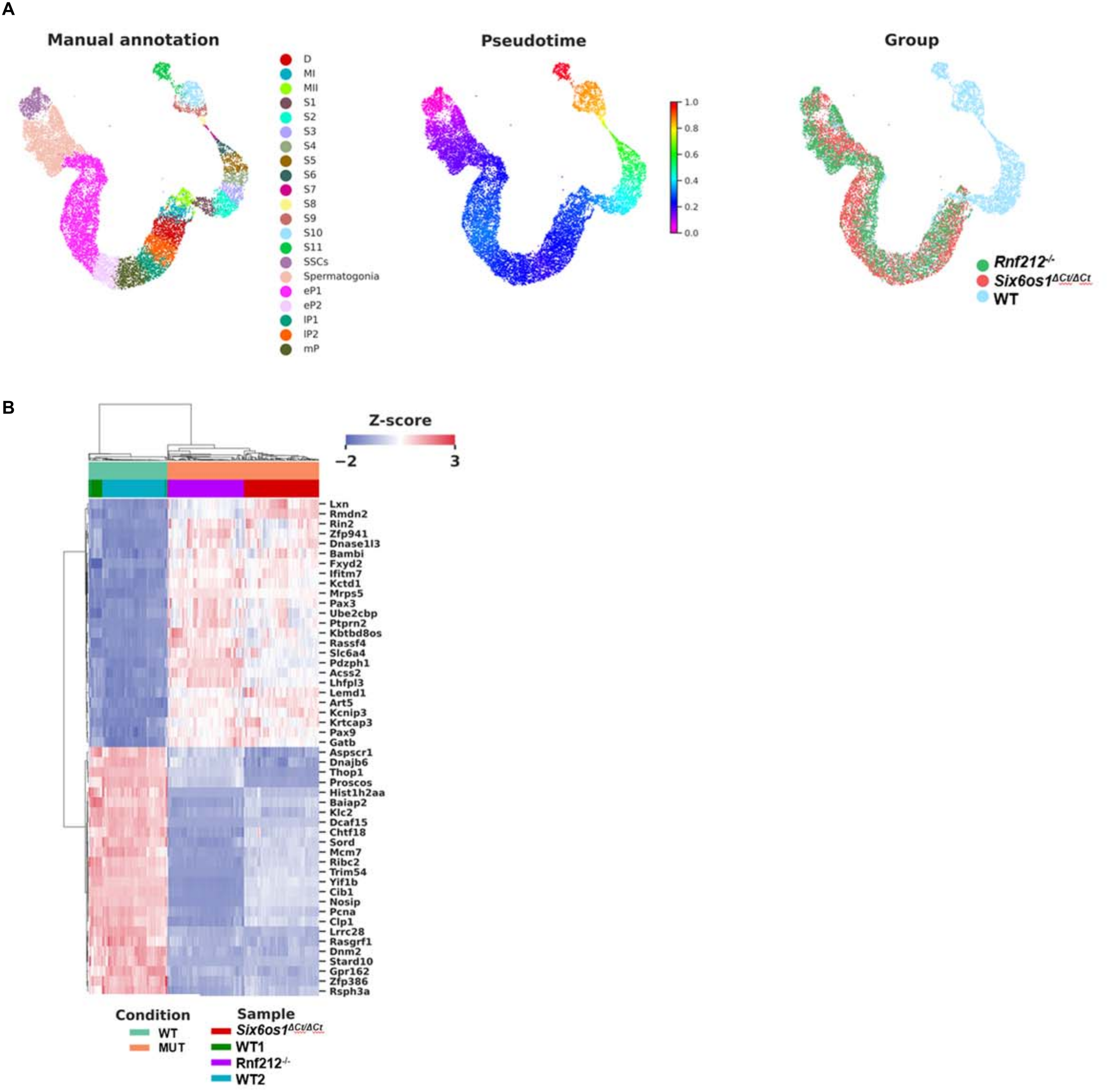
scRNAseq analysis of *Six6os1^ΔCt/ΔCt^* and *Rnf212^-/-^* show similar transcriptomic profile and cellularity. Single-cell transcriptomic profiling of whole testis from *Rnf212^-/-^* and *Six6os1**^ΔCt/ΔCt^*** mutants reveals a shared meiotic-arrest landscape. **A,** UMAP projection of the integrated dataset showing manual annotation of germ-cell states and somatic populations (left). Inferred pseudotime (middle) capturing the spermatogenic progression from spermatogonia through meiotic prophase into post-meiotic stages. UMAP projection colored by genotype (right) showing that both *Rnf212^-/-^ and Six6os1^ΔCt/ΔCt^* samples display a similar distribution along the trajectory, with depletion of late/post-meiotic compartments relative to WT and accumulation of meiotic-stage transcriptional states consistent with the shared meiotic blockade. **B,** Heatmap corresponding to top DE genes in cells from the MI arrested subpopulation reveals a common expression pattern between cells from *Rnf212*^-/-^ and *Six6os1*^ΔCt/ΔCt^ mutants when compared to WT cells from the same differentiation stage. Legend indicates condition (WT or MUT) and sample (WT1, WT2, *Rnf212*^-/-^ and *Six6os1*^ΔCt/ΔCt^) for top bars in the heatmap. The number of cells used are WT1 (1,308), WT2 (3,012), Rnf212^-/-^ (3,578) and Six6os1^ΔCt/ΔCt^ (7,340).

### SIX6OS1’s C-terminus forms structurally distinct species under denaturing conditions

Our genetic analysis indicates that SIX6OS1’s meiotic functions can be separated into the established role of its N-terminal coiled-coil region in chromosome synapsis (*20*) and a distinct role of its distal C-terminus in CO designation/maturation. We therefore purified and analysed the conserved C-terminal 120 amino-acid region of human SIX6OS1 (amino-acids 468–587; SIX6OS1c) to determine whether it adopts a defined structural state and/or mediates protein interactions relevant to CO maturation.

The phenylalanine-rich motifs of SIX6OS1c (e.g. FxFxFxF) are reminiscent of a peptide sequence (FKFEFKFE) that forms cross-β filaments by phenylalanines interdigitating in hydrophobic interfaces between β-strands (*37*). We therefore wondered whether this conserved phenylalanine-rich region might form cross-β structure. To test this, we purified bacterially expressed SIX6OS1c. We found that SIX6OS1c was largely insoluble, so we purified it under denaturing conditions (8 M urea) (Fig. 6A-C). Recovery from inclusion bodies in denaturant is an established method for the purification of cross-β-forming proteins (*38*). Ni-NTA purification yielded three SDS-PAGE bands at approximately 17, 20 and 30 kDa (Fig. 6A); the expressed construct has a theoretical mass of 17 kDa. We confirmed by mass spectrometry that they all correspond to the full SIX6OS1c sequence. As SIX6OS1c contains no cysteine residues, this cannot be due to disulphide formation, and we avoided carbamylation by using freshly deionising urea (*39*). We observed the same tri-band pattern for a shorter construct encompassing the final 67 residues (amino-acids 521–587; SIX6OS1c core), shifted downwards by the expected mass difference (Fig. 6A), indicating that the conserved phenylalanine-rich region is sufficient to generate these denaturant-stable species.

**Figure 6.**
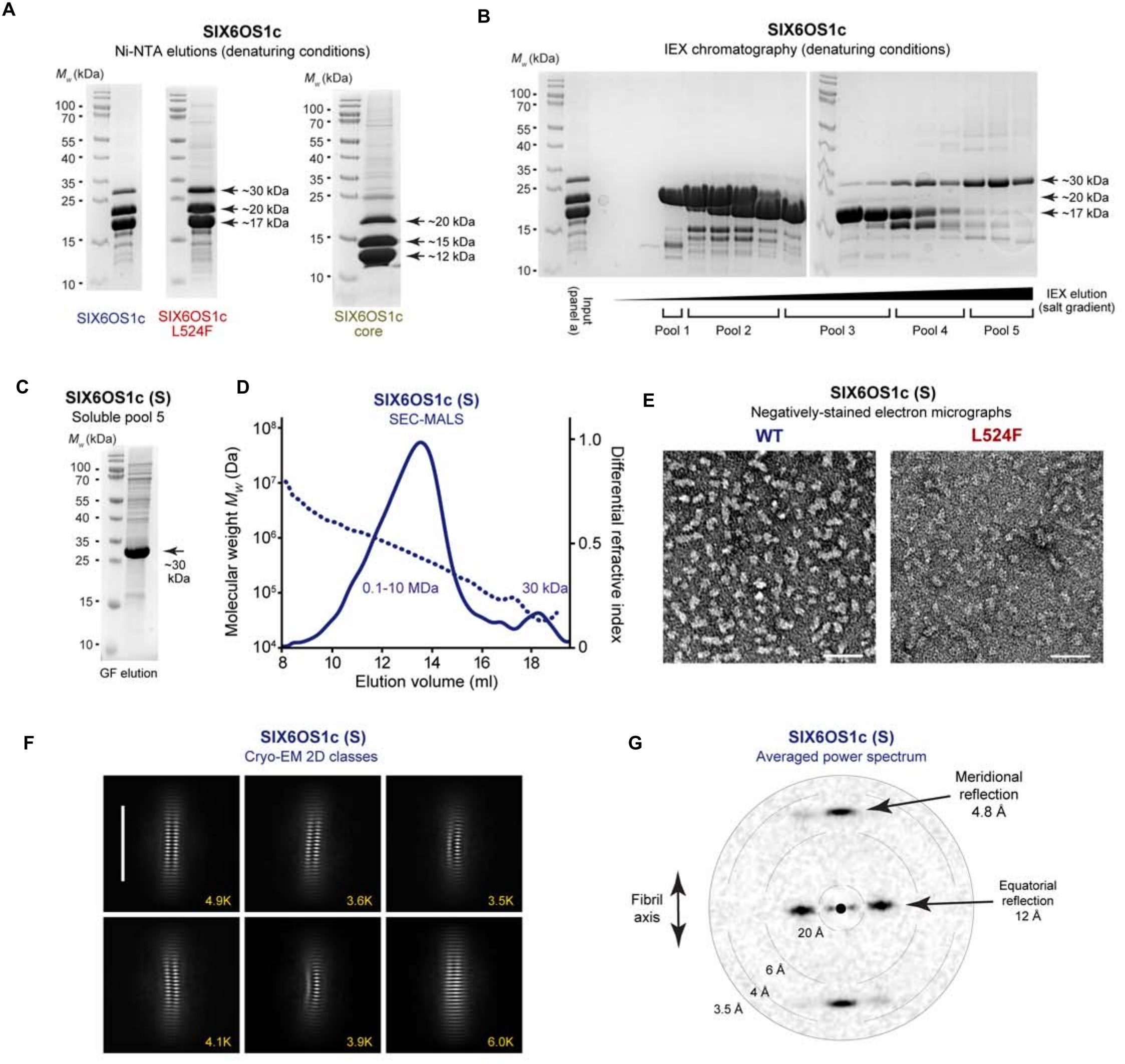
SIX6OS1c forms cross-β fibrillar structures *in vitro*. **A,** SDS-PAGE of SIX6OS1c wild-type, L524F and core constructs purified by Ni-NTA (denaturing). Mass spectrometry demonstrated that approximately 17, 20 and 30 kDa bands correspond to the full SIX6OS1c sequence (theoretical mass – 17 kDa). Their apparent sizes reduced to approximately 12, 15 and 20 kDa for SIX6OS1c core (theoretical mass – 11 kDa). **B**, Ion exchange (IEX) chromatography (denaturing) of SIX6OS1c, indicating that the 17, 20 and 30 kDa species partially separated and were processed as separate pools (1–5). **C**, SDS-PAGE of pool 5 (30 kDa species) following refolding and gel filtration in soluble conditions; subsequently referred to as SIX6OS1c (S); refolding of all pools is shown in fig. S10a. **D**, SEC-MALS analysis of SIX6OS1c (S), showing differential refractive index (dRI; solid lines) profiles with fitted molecular weights (Mw; dashed lines) across elution peaks. SIX6OS1c (S) eluted as a minor species of 30 kDa and 75 kDa, with most material forming a full range of masses up to 10 MDa. **E**, Electron micrographs (negatively-stained) of SIX6OS1c (S) wild-type (left) and the L524F mutant (right). Scale bars, 50 nm. Additional EM panels of higher-order fibrillar structures are shown in fig. S10d-g. **F**, Cryo-EM reference-free 2D class averages of SIX6OS1c (S) showing 4.8 Å striations that are characteristic of cross-β fibril structures. Selected classes are shown here with corresponding particle numbers (K, thousands); all 49 classes from 112,192 particles are shown in fig. S11a. Scale bars, 100Å. **G**, Averaged power spectrum of all SIX6OS1c (S) 2D class averages, with the fibril axis vertical. The meridional reflection at 4.8 Å corresponds to the cross-β striations; across individual classes, the fitted spacing is 4.81 ± 0.01 Å (mean ± s.d.). The equatorial reflection at approximately 12Å arises from the lateral separation between parallel β-sheet tracts.

To test whether these species correspond to discrete molecular states in solution, we purified SIX6OS1c by ion exchange chromatography under denaturing conditions. The 17, 20 and 30 kDa bands separated across elution fractions (Fig. 6B). Ion exchange resolves species by the number and arrangement of charges, so the separation of bands over chromatography implies that they are distinct pre-existing species in solution rather than the same species forming multiple bands as a consequence of processing for SDS-PAGE. Hence, we conclude that the 17, 20 and 30 kDa bands of SIX6OS1c are biochemically distinct species in solution. It is notable that denaturant and SDS-stable oligomeric species are recurrent properties of cross-β filament proteins *in vivo* and *in vitro*(*40*). Whilst we cannot conclusively assign their oligomeric states or conformations, one speculative explanation is that the three species observed represent a monomer (17 kDa), dimer (30 kDa) and an intra-molecularly bound monomer (20 kDa). Finally, we attempted refolding and transfer into soluble buffer conditions. Most ion exchange pools precipitated heavily; however, the pool enriched for the 30 kDa species remained largely soluble (Fig. 6C and fig. S10a). We refer to this refolded, soluble material as SIX6OS1c (S), and used it for subsequent structural and binding analyses.

### SIX6OS1c forms cross-β fibrillar structures in solution

We wondered whether cross-β structure may account for the unusual behaviour of recombinant SIX6OS1c, so assessed its structure in solution and by electron microscopy (EM). Far-UV circular dichroism (CD) spectra of SIX6OS1c (S) were characteristic of β-structure, with a pronounced negative peak at 215 nm and a positive peak at 195 nm (fig. S10b). Heating from 4°C to 94°C produced only modest changes in spectra, and slight reduction in estimated β-content (fig. S10b), consistent with a thermostable β-structure. SIX6OS1c core displayed similar β-like CD signatures, but was disrupted at higher temperatures (fig. S10c). Thus, refolded SIX6OS1c is a β-rich protein in which its N-terminal end contributes to the structural stability of its C-terminal phenylalanine-rich motif region.

We next assessed the nature of SIX6OS1c’s β-structure. SEC-MALS analysis of SIX6OS1c (S) showed a heterogenous distribution of species (Fig. 6D). In addition to minor species of 30 kDa, most protein had masses of between 100 kDa and 10 MDa (Fig. 6D). Hence, given its chain length of 17 kDa, SIX6OS1c forms remarkably large structures in solution. We next visualised SIX6OS1c (S) by negative-stain EM. We did not observe any long filamentous structures. Instead, we detected numerous elongated structures that were typically 5-10 nm wide and between 20-40 nm in length (Fig. 6E). Additionally, we observed large assemblies (>150 nm wide and >500 nm long), with internal fibrillar structure, present within the insoluble fraction of SIX6OS1c (fig. S10d-g).

Cryo-EM 2D classes of soluble SIX6OS1c revealed an internal structure of two parallel chains, each containing perpendicular striations with regular 4.8 Å spacing (Fig. 6F and fig. S11). Power spectra confirmed meridional reflections at 4.81 ± 0.01 Å (Fig. 6G). This is characteristic of cross-β structure, in which the 4.8 Å striations/reflections are due to β-sheet stacking within protofibrils (*41, 42*). Further, adjacent β-structure tracts are approximately 12 Å apart (Fig. 6G), which is within the range reported for β-sheet packing within amyloid cores (*42, 43*). Whilst it is not possible to determine the number of constituent protofibrils in absence of a three-dimensional model, the two clear β-structure tracts in 2D classes suggest that SIX6OS1c forms cross-β fibrils consisting of at least two interacting β-structure tracts. The observed cross-β structures may represent fully assembled products or may be intermediates for assembly of long regular cross-β filaments (possibly accounting for the large assemblies present within the insoluble fraction). Accordingly, we observed the same 4.8 Å striations and parallel β-structure tracts upon analysing the insoluble material from pools 1-4 of SIX6OS1c that contains species forming the 17 kDa and 20 kDa bands (fig. S11b). Hence, these appear to be intrinsic structural features of the protein rather than being specific to the soluble species that forms the 30 kDa band. Thus, our data show that the recombinant SIX6OS1 C-terminus forms cross-β filaments *in vitro*. This raises the speculative possibility that the same structures could contribute to the structure of the SC central element *in vivo*.

### SIX6OS1c interacts with meiotic pro-CO factors RNF212, RNF212B and HEI10 in vitro

The requirement for the SIX6OS1 C-terminus in class I CO maturation raised the possibility that it may contact pro-CO RING proteins RNF212-RNF212B and HEI10 (*33, 35, 36*). We therefore tested whether SIX6OS1c (S) binds these proteins directly *in vitro* using amylose pull-down assays with MBP-tagged RNF212-RNF212B and HEI10. When mixed in solution, SIX6OS1c (S) interacted robustly with RNF212-RNF212B, and showed a weak potential interaction with HEI10, but did not interact with free MBP (Fig. 7A and fig. S12a). Further, SIX6OS1c interacted with individual RNF212 and RNF212B in a similar manner to the RNF212-RNF212B complex (Fig. 7B; fig. S12b). We confirmed lack of binding between SIX6OS1c (S) and other unrelated MBP-fusion proteins (fig. S12c). As the interactions with RNF212 and RNF212B appeared qualitatively stronger than HEI10, we repeated pull-downs using different SIX6OS1c (S) pools in more stringent conditions, confirming specific, albeit comparatively weak, binding (fig. S12d -e). Hence, our biochemical data indicate that SIX6OS1’s C-terminus binds directly to RNF212 and RNF212B, and retains some affinity for HEI10, albeit the former interactions appear substantially stronger. Does the L524F mutation affect SIX6OS1c’s ability to assemble into cross-β fibrils or bind pro-CO RING proteins? SIX6OS1c L524F produced the same denaturant-stable tri-band pattern as wild-type (Fig. 6A), formed comparable higher-order structures by negative-stain EM (Fig. 6E), and retained binding to RNF212-RNF212B and weak binding to HEI10 in pull-down assays (Fig. 7A; fig. S12a). Thus, L524F does not separate these functions *in vitro*, and the molecular mechanism by which the variant alters class I CO designation and interference in vivo remains unresolved. It remains possible that the substitution subtly alters the balance between these processes in a manner that is not captured by our current structural or binding assays.

**Figure 7.**
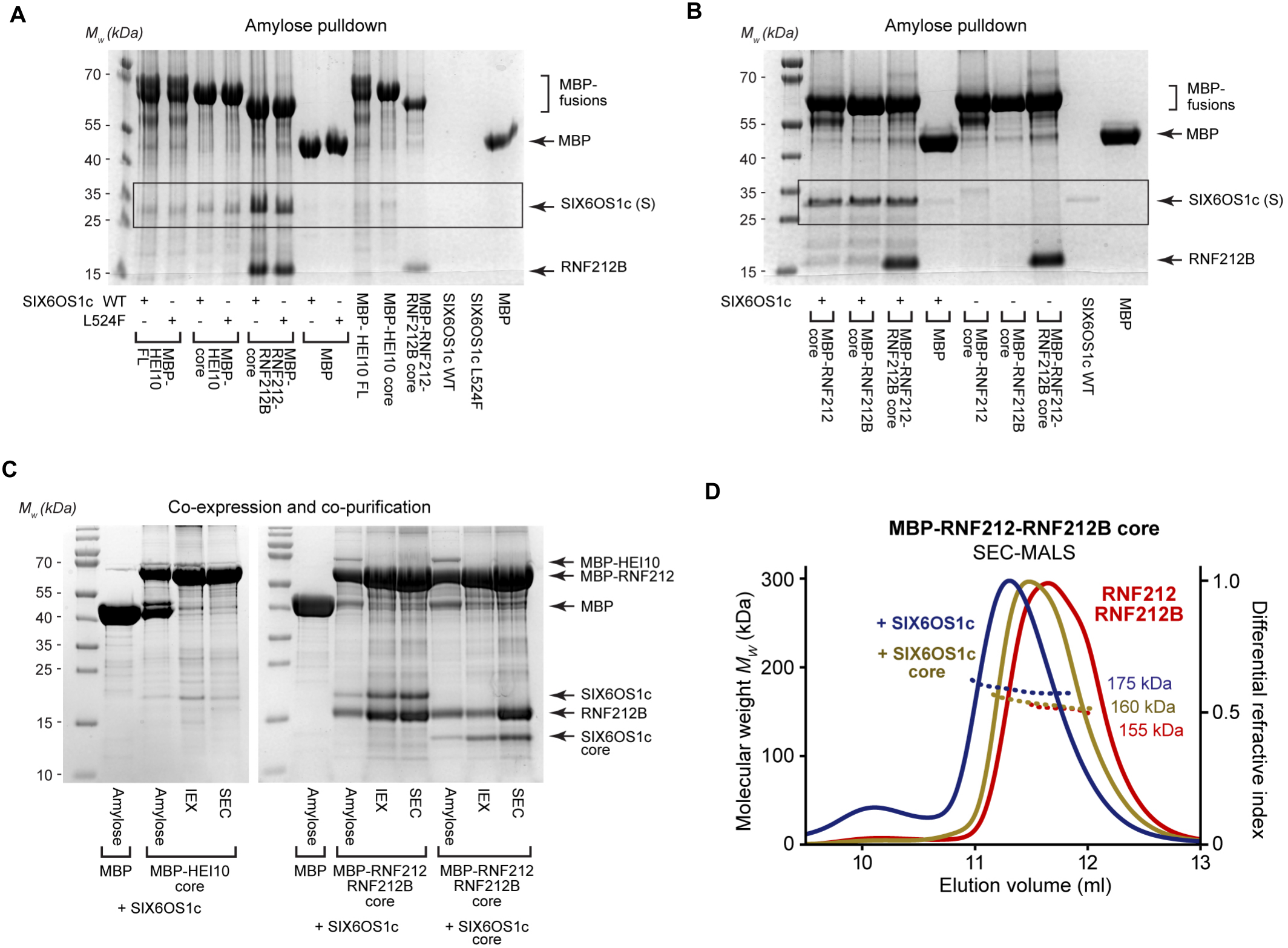
SIX6OS1 binds to RNF212-RNF212B *in vitro*. **A**, Amylose pull-downs of SIX6OS1c (S) following incubation with MBP-fusions of HEI10 full-length and core (amino-acids 1-196), an RNF212-RNF212B core complex (amino-acids 1-154/1-136), and free MBP. **B**, Amylose pull-downs of SIX6OS1c (S) following incubation with MBP-fusions of RNF212 core (amino-acids 1-154), RNF212B core (amino-acids 1-136), the RNF212-RNF212B core complex, and free MBP. **C**, Co-expression and co-purification of MBP-HEI10 core (left) and MBP-RNF212-RNF212B core (right) with SIX6OS1c and SIX6OS1c (core), showing consecutive stages of elution by amylose affinity, ion exchange (IEX) and size-exclusion chromatography (SEC). **D**, SEC-MALS analysis of MBP-RNF212-RNF212B core (red), and its co-purified complexes with SIX6OS1c (blue) and SIX6OS1c core (yellow), showing largely monodisperse species of 155 kDa, 175 kDa and 160 kDa, respectively. The theoretical mass of an MBP-RNF212-RNF212B 2:2 complex is 156 kDa, and SIX6OS1c and core chains are 17 kDa and 11 kDa, respectively. SDS-PAGE of the elution fractions are shown in fig. S12f-h.

We next asked whether these interactions are robust, and whether they depend on the denaturation and refolding used to obtain SIX6OS1c (S). Co-expression of SIX6OS1c with the RNF212–RNF212B core complex rendered it soluble, and all species co-purified through amylose affinity, anion exchange and size-exclusion chromatography (Fig. 7C). The stability of the complex over these consecutive chromatography steps indicates strong binding, which must be at least in the low micromolar/high nanomolar range. Further, SEC-MALS gave a monodisperse peak of 175 kDa (Fig. 7D and fig. S12f -g), consistent with an RNF212–RNF212B 2:2 complex (155 kDa) plus one or two copies of SIX6OS1c. The SDS-PAGE appearance is consistent with a 2:2:1 complex (S12f-g). However, it remains possible that the SEC-MALS peak contains both unbound and bound RNF212-RNF212B complex, with the mass reflecting an average of the two species. We also purified and analysed complexes between RNF212-RNF212B core and SIX6OS1c core, confirming stable complex formation and species on SEC-MALS consistent with the same oligomer interpretation (Fig. 7C-D and S12h). In contrast, co-expression with HEI10 core retained only low amounts of soluble SIX6OS1c during purification (Fig. 7C). Hence, we conclude that SIX6OS1c binds strongly to RNF212-RNF212B and weakly to HEI10, in which the later may be residual property owing to conserved underlying structure of pro-CO RING proteins. Notably, the same binding selectivity was observed for co-expressed soluble SIX6OS1c and the soluble refolded pool 5 (S), validating our previous analysis of the refolded SIX6OS1c material.

In summary, the SIX6OS1 C-terminus forms cross-β fibrillar assemblies *in vitro* and directly binds strongly to RNF212-RNF212B and weakly to HEI10, providing a possible direct physical link between a structural component of the SC’s central element and pro-CO RING proteins. Hence, our biochemical findings lead to the prediction that recruitment of RNF212 and RNF212B may be impaired in *Six6os1^ΔCt/ΔCt^* and *Six6os1^SWKR/SWKR^* mouse strains.

### SIX6OS1 controls RNF212/RNF212B localisation independently of HEIP1 loading

To test whether the *Six6os1* C-terminal phenotype reflects impaired function of the pro-CO RING proteins RNF212 and RNF212B, we analysed their localisation in *Six6os1^ΔCt/ΔCt^* and *Six6os1^SWKR/SWKR^* spermatocytes. In both mutants, we observed a profound reduction of RNF212B, albeit with some detectable foci, and complete absence of RNF212 foci at prospective CO sites (Fig. 8A), despite the expression of both RNF212 and RNF212B proteins in testis tissue extracts in *Six6os1^ΔCt/ΔCt^* (Fig. 8B). Previous studies have shown that RNF212/RNF212B localise to chromosome axes independently of meiotic DSB formation, accumulating along pseudo-synapsed axes in *Spo11*-null spermatocytes(*34, 35*) . However, because these chromosomes undergo non-homologous synapsis, this does not resolve whether their loading depends on synapsis itself or on other axis-associated features. To address this, we examined RNF212 and RNF212B localisation in *Six6os1;Spo11* double-mutant spermatocytes, which fail to assemble the SC central region, as confirmed by SYCP1/SYCP3 colabelling. Whereas *Spo11^-/-^* spermatocytes display extensive SYCP1-positive non-homologous synapsis, SYCP1 is absent from chromosomes axes in the double mutant (Fig. 8C). RNF212 and RNF212B were likewise absent from chromosome axes in the double mutant cells (Fig. 8D). Thus, RNF212/RNF212B foci localisation does not require SPO11-induced DSBs or the recombination intermediates arising from them, but depends on SC central-region assembly.

**Figure 8.**
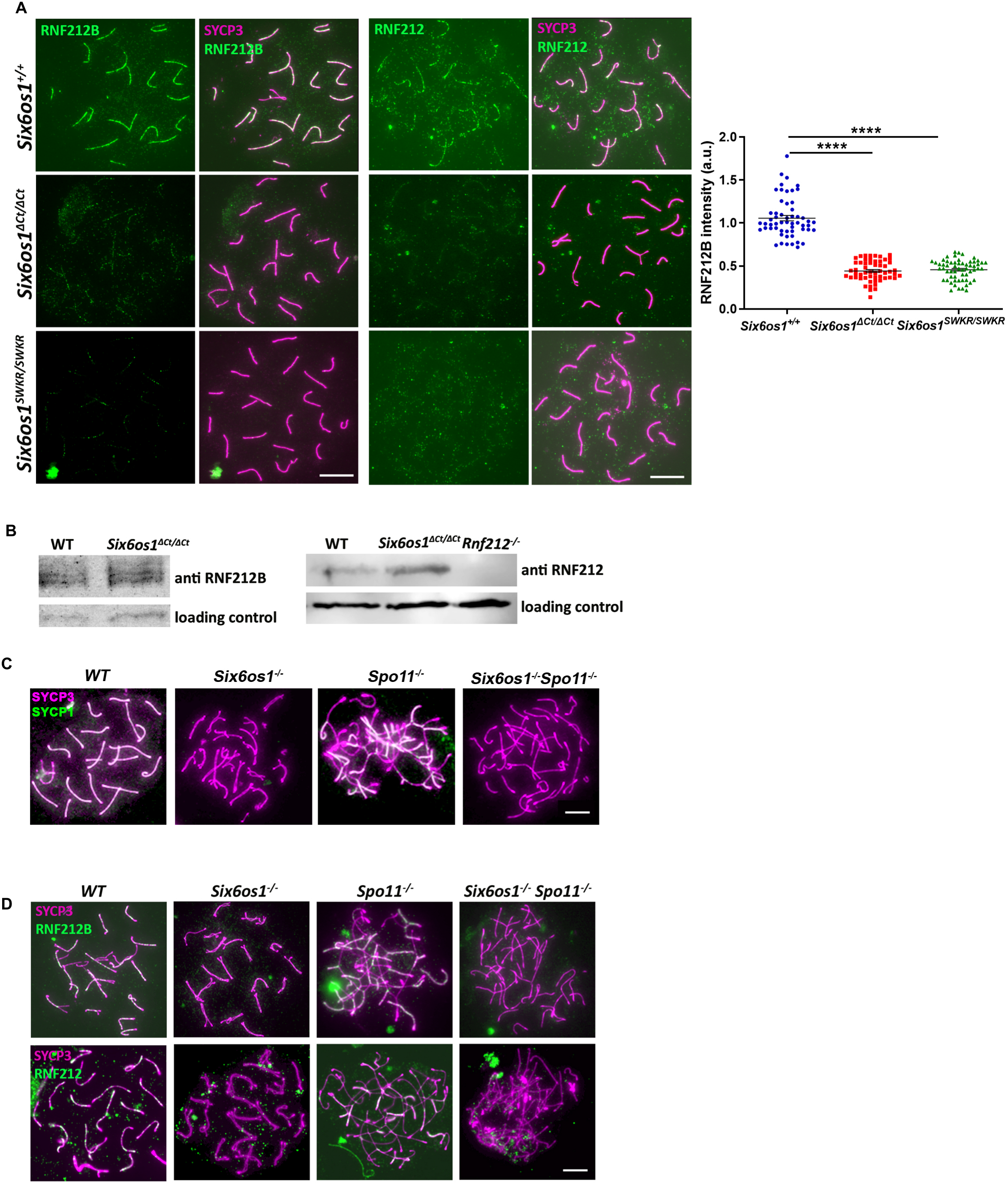
SIX6OS1 is required for RNF212-RNF212B localization in vivo. **A**, Co-labelling of SYCP3 and RNF212B or RNF212 in *Six6os1^+/+^, Six6os1^ΔCt/ΔCt^* and *Six6os1^SWKR/SWKR^* pachynema spermatocytes. While numerous RNF212B foci are detected along synapsed chromosome axes in wild-type cells, the RNF212B signal is dramatically reduced in both *Six6os1* mutant genotypes. The quantification of the RNF212B intensity are shown in right panel. In contrast to wild type, RNF212 signal is not detectable in *Six6os1^ΔCt/ΔCt^* and Six6os1^SWKR/SWKR^ spermatocytes. **B,** Western blot analysis of testis tissue extracts. RNF212B and RNF212 RNF212B was detected in WT and *Six6os1^ΔCt/ΔCt^* (left), and RNF212 WT, *Six6os1^ΔCt/ΔCt^* and *Rnf212^-/-^* (right). Loading controls are shown below each blot. **C,** Co-labelling of SYCP3 and SYCP1 in WT, *Six6os1^-/-^, Spo11^-/-^*, and *Six6os1^-/-^ Spo11^-/-^* spermatocytes. **D**, Co-labelling of SYCP3 and RNF212B or RNF212 in WT, *Six6os1^-/-^, Spo11^-/-^*, and *Six6os1^-/-^ Spo11^-/-^* spermatocytes. Two-tailed Welch’s t-test analysis: ****p<0.0001. Bar in all panels, 10 μm. All experiments have been carried out in at least 3 mice and at least 15 cells per mouse. See staging criteria in Methods section.

To further define the relationship between SIX6OS1 and class I CO control, we examined the HEIP1 (*44*), a conserved pro-CO factor proposed to act before RNF212 and RNF212B (*45*). HEIP1 associates with meiotic chromosome axes early in prophase I, yet ultimately marks the sites of class I COs through its functional interaction with HEI10 (*45*). In both *Six6os1^ΔCt/ΔCt^* and *Six6os1^SWKR/SWKR^* spermatocytes, HEIP1 formed abundant and persistent axis-associated foci at pachynema, with numbers comparable to wild type, in marked contrast to the strong reduction of RNF212 and RNF212B foci in the same mutants (fig S13a). Moreover, HEIP1 foci remained readily detectable in *Spo11^−/−^;Six6os1^−/−^* spermatocytes, in which SC central-element assembly is abolished and RNF212/RNF212B fail to localise to chromosome axes (fig. S13b). Thus, HEIP1 axis association is preserved in the absence of SIX6OS1 and SC central region assembly, whereas efficient RNF212/RNF212B localization depends on SIX6OS1.

## Discussion

The identification of SIX6OS1 as a modular determinant of both synapsis and class I CO control establishes that the mammalian SC central region is not merely a passive scaffold, but an active and compositionally specialised compartment that shapes CO designation, maturation and interference.

In mammals, SIX6OS1 was previously implicated in SC assembly through multivalent interactions with SYCE1, and disruption of either SYCE1–SIX6OS1 interface abolishes synapsis and causes infertility, precluding assessment of CO patterning(*20*). The allelic series presented here disentangles these functions by showing that the N-terminal coiled-coil domain of SIX6OS1 is required for SC assembly, whereas its distal C-terminal region is dispensable for synapsis but essential for class I CO maturation, efficient chiasma formation and proper interference. Thus, in mammals, synapsis and CO control can be genetically uncoupled within a single central element protein. This functional modularity is consistent with previous studies in other systems showing that distinct regions of SC proteins can differentially control synapsis and CO recombination, including the N-terminal domains of budding-yeast Zip1 and the C-terminal region of *C. elegans* SYP-4; among our alleles, p.Phe513Leu shows a partial but markedly milder resemblance to the latter, with preserved synapsis and altered CO patterning (*14, 16, 20, 46*). By contrast, the *Six6os1^ΔCt/ΔCt^* and *Six6os1^SWKR/SWKR^* alleles produce a substantially more severe CO phenotype than the reported *C. elegans* SYP-4 C-terminal mutants, with loss of late class I CO markers and predominantly univalent chromosomes. Thus, although the underlying functional modularity appears conserved, the consequences of disrupting the C-terminal region differ markedly between species and alleles.

The SIX6OS1 C-terminal mutants extend these observations by genetically linking the SC central element to the hierarchy of factors controlling mammalian class I COs. The strong cytological resemblance to *Rnf212* deficiency and the concordance in single-cell transcriptomic outcomes, together with preserved HEIP1 loading and the strong reduction of RNF212/RNF212B localization in the *Six6os1* mutants, indicates that the SIX6OS1 C-terminus is required for efficient localization of these pro-CO factors in synapsed chromosomes. These data position SIX6OS1-C-terminus as a critical functional nexus linking early recombination intermediates to the accumulation of pro-CO factors along synapsed chromosome axes. This supports a model in which the SC central region functions as a selective compartment that organises recombination factors and constrains their dynamics to ensure meiosis-specific CO outcomes.

Consistent with this view, studies in other model organisms have shown that perturbation of SC central region components alters CO pathway choice and interference. In budding yeast, the Ecm11–Gmc2 complex modulates DSB homeostasis and promotes ZMM-dependent recombination outcomes (*15*). In *Arabidopsis*, loss of the transverse filament ZYP1 abolishes interference and uncouples CO number from chromosome axis length despite ongoing class I CO formation(*47*). Earlier work in *C. elegans* first established the SC as a dynamic compartment capable of redistributing pro-CO factors (*48*) and subsequently proposed diffusion within the SC as a mechanism for chromosome-scale coordination of CO designation (*49*). Direct single molecule measurements have since demonstrated one-dimensional mobility of the pro-CO RING protein ZHP-3 within the SC (*50*). Related diffusion-mediated coarsening models were subsequently developed for HEI10 in Arabidopsis (*51*).

The coarsening scheme requires that the pro-CO protein first be loaded along the length of the synaptonemal complex, since redistribution can only act on material that is already in place; in *Arabidopsis*, HEI10 is loaded in proportion to SC length, both at and between recombination intermediates, before coarsening begins (*51*). In *Six6os1^ΔCt/ΔCt^* and *Six6os1^SWKR/SWKR^* spermatocytes this condition is not met: the central region assembles, yet RNF212 is undetectable and RNF212B is reduced to a few residual foci, so that no pool is available for redistribution and the step that fails precedes the redistribution these models describe. In the p.Phe513Leu allele HEI10 and RNF212B load normally, and their foci increase in number, as coarsening predicts when the amount available for exchange changes (*52*). Alternatively, interference has been explained by the physical interaction of recombination complexes with the underlying chromosome structure (*2*), and our data do not discriminate between these frameworks. In mammals, therefore, the spatial control of CO designation and interference depends on a discrete region of a central element protein.

Genetically, the rs1254319 Phe/Leu polymorphism further sharpens this picture by demonstrating that subtle quantitative modulation of SIX6OS1 activity is sufficient to reshape CO landscapes in the absence of detectable SC defects. Increased class I CO number and reduced interference, in the absence of detectable synapsis defects, indicate that central element function can tune recombination output without compromising SC assembly. Similar phenotypic effects have been observed upon perturbation of SC central region components in other systems, where CO number and interference can be uncoupled (*52*). In this context, the Phe/Leu allele may alter the efficiency with which recombination intermediates are stabilised or selected for CO fate, potentially contributing to the increased number of MLH1-marked class I CO sites and reduced interference observed along chromosomes.

The allele that truncates the SIX6OS1 C-terminus while preserving autosomal synapsis is particularly informative for disentangling SC structure from CO maturation. The profound reduction in chiasmata and loss of late class I CO markers in this background indicates that an apparently intact SYCP1–central element lattice is not sufficient to support the maturation of recombination intermediates into COs (*2*) . This conclusion is consistent with recent conditional ablation studies in yeast showing that local SC assemblies contribute to the maintenance of CO recombination complexes, whereas continuous end-to-end synapsis is not strictly required for crossover-specific dHJ resolution (*53*). Together with work in yeast indicating that key aspects of CO patterning can be established prior to or independently of full SC polymerisation (*15*), these findings are consistent with a hierarchical organisation in which early ZMM-dependent designation events commit recombination intermediates to the CO pathway, while SC-associated structures, such as SIX6OS1’s C-terminus, contribute to the maturation, stabilisation and spatial patterning of COs.

Our biochemical data reveal two properties of the SIX6OS1 C-terminus that suggest possible direct mechanistic links between SC central element organisation and class I CO regulation. Firstly, recombinant and refolded SIX6OS1c assembles into cross-β fibrils *in vitro*, containing at least two interacting β-structure tracts. These features were observed both for the soluble pool of SIX6OS1c and for its insoluble pools. We speculate that observed structures may represent intermediates in the assembly pathway of full cross-β filaments. Importantly, our findings suggest that the SIX6OS1 C-terminus may contribute a structurally distinct component to the SC central region that is uniquely not based on coiled-coil architecture. Secondly, SIX6OS1c forms a stable, monodisperse complex with RNF212-RNF212B, providing a direct physical link between a central element protein and pro-CO machinery. These observations are consistent with the failure of class I CO markers to accumulate on synapsed chromosomes when the SIX6OS1 C-terminus is disrupted *in vivo*. However, both C-terminal alleles replace this region as a whole with ectopic sequence, so these phenotypes cannot be attributed specifically to the Phe-rich motifs or to cross-β assembly.

These findings raise key mechanistic questions. Does the SIX6OS1 C-terminus assemble into cross-β structures within the SC *in vivo*, and if so, are these assemblies uniformly distributed or enriched at (or between) CO-designated sites? How are SIX6OS1 assembly and pro-CO factor binding coordinated? Firstly, it is not currently possible to determine whether SIX6OS1c forms cross-β filaments within the native SC – the structures observed *in vitro* may or may not reflect those formed *in vivo*, and the cellular environment may impose structures that cannot be captured in an *in vitro* context. Nevertheless, the solubility and monodisperse nature of SIX6OS1c upon co-expression with RNF212-RNF212B suggests that the bound and cross-β states may be mutually exclusive, which is consequential as pro-CO factors are only present at distinct foci. Hence, one possibility is that SIX6OS1c exists in alternative, regulated states, for example a structural assembly state supporting central element organisation and a bound state promoting RNF212/RNF212B recruitment and HEI10-dependent CO maturation. Alternatively, pro-CO factors may associate directly with higher-order SIX6OS1 assemblies.

Notably, the L524F variant does not overtly disrupt either cross-β assembly or pro-CO factor binding in vitro, suggesting that the *in vivo* CO patterning phenotype of the F513L mouse mutant may arise from subtle effects, such as shifts in assembly equilibria, altered factor residence times, or changes in their spatial distribution along synapsed chromosomes. Addressing these possibilities will require structural analysis of SIX6OS1 assemblies, mapping of RNF212/RNF212B and HEI10 interaction interfaces, and the generation of separation-of-function alleles.

Primary-sequence conservation is a poor guide to relationships among SC central-element proteins, which can evolve rapidly despite conservation of the overall tripartite SC architecture (*54, 55*). A particularly close functional parallel to SIX6OS1 is provided by *C. elegans* SYP-4, whose disordered C-terminal region is dispensable for synapsis but required for CO assurance and interference; conserved phenylalanines within this region also contribute to recruitment of a pro-CO RING protein (*16*). In *Drosophila*, Corolla has been proposed as a likely SYP-4 orthologue, and a hypomorphic allele can support SC assembly while recombination remains impaired (*56*). *Arabidopsis* SCEP3 provides a structural, rather than strictly functional, parallel: it contains phenylalanine-rich disordered regions and a coiled-coil domain, but its complete loss also disrupts synapsis (*13, 21*). Budding yeast uses a more divergent central-element architecture, including the Ecm11-Gmc2 complex, yet its SC central region also contributes to CO control (*57, 58*). Among these examples, SYP-4 most closely resembles SIX6OS1 in separating a C-terminal recombination function from gross SC assembly. Our biochemical data further show that the SIX6OS1 C-terminus associates directly with RNF212-RNF212B. These comparisons support a conserved role of the SC central region in CO regulation, although the molecular components that provide this function differ substantially between lineages.

These findings may also be relevant for human reproductive genetics. A growing number of infertility-associated variants have been identified in genes encoding structural SC components, including *SYCP1, SYCE1, SYCE2, SYCP2, SYCP3* and *SIX6OS1*, often disrupting synapsis rather than recombination itself (*59–62*) (*63, 64*). In addition, common variation at SIX6OS1 has been associated with recombination phenotypes and implicated in maternal meiotic aneuploidy risk (*17, 18*).

Our results show that a naturally occurring *SIX6OS1* variant can modulate class I CO number and interference without overt synaptic defects, and that distinct domains of SIX6OS1 independently control SC assembly and CO maturation. This identifies the central element protein SIX6OS1 not only as an essential structural component, but also as a quantitative regulator of recombination. Future studies combining high-resolution imaging of SC architecture (*14, 65*), biophysical modelling of HEI10 and E3 ligases dynamics (*66*), and genome-wide recombination analyses in individuals carrying *SIX6OS1* variants should clarify how properties of the central region influence species-specific CO rates and distributions.

In summary, analysis of SIX6OS1 function identifies a molecular connection in mammals between SC assembly and class I CO control and defines the central element as a functional interface where recombination factors, chromosome structure and CO patterning mechanisms are integrated to support CO formation and accurate meiotic chromosome segregation.

## Material and Methods

### Mutant Mice

Rnf212^-/-^, Rnf212b^-/-^, Spo11^-/-^ and Six6os1^-/-^ have been previously generated and described (8, 35, 67)

### Production of polyclonal antibodies against RNF212

Antibodies against RNF212 and SIX6OS1 were produced by Proteogenix. Full-length mouse ORFs (codon optimised for *E. coli*) was expressed as a 7XHis-fusion protein in pET and purified from inclusion bodies using Ni-NTA beads. To generate the antibodies two rabbits and two guinea pig were immunised with the purified protein. Antibodies were then affinity purified against immobilised mouse fusion protein. The antibodies (titer and specificity) against RNF212 and SIX6OS1 were analysed by protein blot analysis and immunostaining using the *Rnf212^-/-^* and *Six6os1^-/-^* as control.

### Immunostaining and spermatocyte staging

To obtain spermatocyte spreads, testicular biopsies were obtained immediately after dissection and processed using a conventional “dry down technique” (*8*). Prophase I substages were assigned on spreads immunostained for SYCP3 (*68*) alone or together with SYCP1, according to SYCP3 axis morphology and the extent of synapsis, inferred from the alignment and thickening of paired chromosome axes and, when available, confirmed by SYCP1 staining: leptotene, short, thin and discontinuous SYCP3 fragments; zygotene, longer, continuous axes that thicken where homologs are synapsed; pachytene, thick, fully formed axes along all autosomes, completely synapsed, with X–Y paired at the PAR; diplotene, separating homologous axes that remain associated only at residual sites. Pachytene was subdivided according to autosomal axis morphology and X–Y configuration: early pachytene was defined as complete autosomal synapsis with the X and Y either unsynapsed and carrying thickened PAR axes, engaged in PAR synapsis, or synapsed at the PAR and non-homologously along most of the Y axis. Mid pachytene was defined as bright autosomal axes with the X and Y already desynapsing and remaining synapsed only along a short PAR axis, the direction of the transition being resolved on the SYCP1 signal whenever the double staining was available. Late pachytene was defined as still brighter autosomal axes with a characteristic thickening of their ends, together with long and thin non-PAR X and Y axes (*68*).

Immunostaining was carried out using primary antibodies guinea pig αRNF212 (1:200, ProteoGenix SAS), rabbit αRNF212B (1:750, ProteoGenix SAS), guinea pig αRNF212B (1:750, ProteoGenix SAS), mouse αSYCP3 IgG sc-74569 (1:1000, Santa Cruz), rabbit αSYCP3 serum K921 (1:200, provided by Dr. José Luis Barbero, Centro de Investigaciones Biológicas, Spain), mouse αMLH1 51-1327GR (1:20, BD Biosciences), mouse αCDK2 sc-6248 (1:20; Santa Cruz), rat αRPA2 2208S (1:100, Cell Signaling #2208), mouse αHEI10 TA502700 (1:60, Origene Technologies 4H3), rabbit αSYCP1 serum K919 (1:200, provided by Dr. José Luis Barbero, Centro de Investigaciones Biológicas, Spain), guinea pig αSYCE1 (1:100, provided by Dr. C Hoog, Karolinska Institutet, Sweden), guinea pig αSYCE2 (1:100, provided by Dr. C Hoog, Karolinska Institutet, Sweden), rabbit αCNTD1 (1:300, provided by Dr. A. Toth, Universität Dresden, Germany) , rabbit αTEX11 (1:60, provided by Dr. J. Wang, University of Pennsylvania, US), rabbit αMSH4 ab58666 (1:50, abcam), rabbit αHEIP1 (1:200, provided by Dr. Thomas Robert, CNRS, France), human αACA 15-235 (1:20, Antibodies Incorporated), rabbit αRAD51 (1:50, PC130 Calbiochem), rabbit αDMC1 (1:500, ProteoGenix SAS), rabbit αBRME1 (1:200, ProteoGenix SAS) and rabbit αSIX6OS1 (1:200, ProteoGenix SAS) (*8*). The secondary antibodies used conjugated with fluorochromes were goat Alexa 555 α-mouse A-32727, goat Alexa 488 α-mouse A-11001, donkey Alexa 555 α-rabbit A-31572, goat Alexa 488 α-rat A-11006 (1:200, ThermoFisher Scientific), goat Alexa 488 Fab α-rabbit 111-547-003 and rhodamine (TRICT) donkey α-human 709-025-149 (1:100, Jackson Immunoresearch). Slides were visualised using a microscope (Axioplan2; Carl Zeiss, Inc.) with 63× objectives. Images were taken with an ORCA-ER (Hamamatsu) and processed with OPENLAB 4.0.3 and Photoshop (Adobe).

### Western blotting

Western blot analysis of RNF212, RNF212B and SIX6OS1 expression in WT, *Six6os1^ΔCt/ΔCt^*, *Six6os1^SWKR/SWKR^*, *Six6os1^Leu/Leu^* and *Rnf212^-/-^* mutant testis tissue extracts was performed using primary antibodies rabbit αRNF212B R2 (1:2000, ProteoGenix SAS), guinea pig αRNF212 (1:2000, ProteoGenix SAS) and rabbit αSIX6OS1 R2 (1:3000, ProteoGenix SAS). Secondary DyLight conjugated α-rabbit (DyLight 800, 35571 Thermo-Scientific) and HRP conjugated Goat αguinea pig IgG (Thermo-Scientific, A18769) were used at 1:10000 dilution. ECL Select Western Blotting Detection Reagent (GE Healthcare) was used. Antibodies were detected using a LI-COR Oddysey M Imager.

### Generation of CRISPR/Cas9-Edited

Mouse lines were developed at the Transgenic Facility of the IBSAL-University of Salamanca, Spain, under ethical approval code JCyL-1084 from the Institutional Animal Welfare Ethics Committee. sgRNAs were used to generate *Six6os1^Leu/Leu^, Six6os1^ΔCt/ΔCt^ and Six6os1^SWKR/SWKR^* mutant mice targeting the last exon of the *Six6os1* gene sequence. The crRNAs, the tracrRNAs, and the ssODNs were produced by chemical synthesis by IDT. The crRNA and tracrRNA were annealed to obtain the mature sgRNAs and complexed with the Cas9 protein before being microinjected into B6/CBA F2 zygotes (*69*). Edited founders were identified by PCR amplification and Sanger sequencing. Selected *Six6os1* mutant founders, carrying the desired alleles, were crossed with wild-type C57BL/6 J mice to generate heterozygous mice that were crossed to give rise to the edited homozygotes mutant mice (see *SI Appendix* for the sequence of sgRNAs and primers).

*Six6os1^Leu/Leu^* humanised mice were generated by CRISPR/Cas9 editing, using a sgRNAs targeting the junction between intron 17 and exon 18 (5’ –TATTCTTCAGGAAACTTATT-3’), together with a template ssODN that contains the mutation TTT>TTA, that results in the change of Phe>Leu in the residue 513 (5’-TTAATGTTTATCTATTGTATGCAATATTGTAATCTAGTAGATTGTTTTATATAACATGA ATACAATGATATTTTAATATTTATATTCTgCAGGAAAtTTgTTaGGAAAATCAGAAGGAGAAGATGCCTTCACATTTTCTTTTTCATCAGACTCTTCTCACACATTTGGAGCTGGAAAAGA-3’). Edited founders were identified by PCR amplification with primers aligning outside the targeted region (F 5’-TGCCTTTCATAGAACCAAGGACAA-3’ and R 5’-ATCTTTTCCAGCTCCAAATGTGTG-3’, generating an amplicon of 256 bp) followed by Sanger sequencing. The selected *Six6os1^+/Leu^* founders, carrying the desired alleles, were crossed with wild-type C57BL/6 J mice to generate the heterozygous mice that were crossed to give rise to the edited homozygous mutant mice *Six6os1^Leu/Leu^* mice.

*Six6os1^ΔCt/ΔCt^* mice were generated by CRISPR/Cas9 editing, using two sgRNAs targeting the exon 18 (5’ TGAGGATGAAAAATCTTTTG 3’ and 5’ AACTTATTTGGAAAATCAGA 3’), resulting in a deletion of 141 nucleotides. *Six6os1^SWKR/SWKR^* mice were generated by CRISPR/Cas9 editing, using two sgRNAs targeting the exon 18 (5’ TGAGGATGAAAAATCTTTTG 3’ and 5’ TCTTCTCACACATTTGGAGC 3’), resulting in a guanine insertion at nucleotide position 1605. Both C-terminal edited founders were identified by PCR amplification with primers aligning outside the targeted region (F 5’ CTGGACATGCATGCTATTCTCT 3’ and R 5’ ACTGATCAGCTAGTGTCACAAA 3’, generating an amplicon of 515 bp for *Six6os1^ΔCt/ΔCt^* mice and an amplicon of 657 bp for *Six6os1^SWKR/SWKR^* mice), followed by Sanger sequencing, and were crossed to generate homozygous mutant mice

### Measurement of total axis length and relative intensity of SIX6OS1

Total SYCP3 axis length per pachytene nucleus was measured in Fiji with a custom macro that, within a manually drawn region of interest per cell, segments the axes against a local background estimate, reduces them to a one-pixel skeleton and sums the Euclidean length of all branches with Analyze Skeleton (2D/3D), calibrated in micrometres from the image metadata. Every object selected by the macro was reviewed manually, non-axial signal and the X and Y axes were discarded, and the value reported is the summed path length of the autosomal SCs, without doubling for the two lateral elements. SIX6OS1 fluorescence intensity was quantified using a custom Fiji/ImageJ macro that automatically segmented chromosome axes defined by SYCP1 or SYCP3 immunofluorescence, followed by manual verification. Mean SIX6OS1 fluorescence intensity was measured within the selected regions on the original images and normalized to the corresponding SYCP1 or SYCP3 signal.

### CO interference measurement

CO positions along the AE were determined by immunofluorescence in pachytene spermatocytes with MLH1 (CO), ACA (centromere) and SYCP3. In these images, the distance of the MLH1 foci to the centromeric signal was measured, as well as the distance to other MLH1 foci present in the same AE. With these measurements, the CO interference was calculated using the software CODA, applying the gamma interference model and the Beam-film model independently, considering in both cases two pathways modeling (CO formation via two pathways, interfering (ν for gamma model and λ for beam-film model) and non-interfering pathways (p, or proportion of COs from non-interfering pathway). The considered interference ranges were for interference pathway 1 ≤ ν ≤ 20 and 0 ≤ λ ≤ 1 (being ν = 1 and λ = 0 the no interference situation), and for the non-interfering pathway in both cases, 0 ≤ p ≤ 0.5 (p = 0 no interference).

### scRNAseq methodology

Testicular disaggregation from *Rnf212*^-/-^ and *Six6os1^ΔCt/ΔCt^* mice was carried out as previously described (*70*). A single-cell suspension was loaded into a Chromium Single Cell Chip (10x Genomics), aiming to recover around 5000 cells. Libraries were prepared following the manufacturer’s instructions and sequenced on Illumina NovaSeq 6000 (50-bp paired ends). 10x Genomics Cell Ranger (v6.1.2) was used for demultiplexing, alignment, and UMI quantification against the GRCm38 reference. Ambient RNA removal was performed with CellBender (v0.3.0), and corrected matrices were loaded into AnnData objects using Scanpy (v1.9.8). Cell filtering followed a two-step approach, removing cells with more than 20% of counts coming from the top 20 expressed, and those expressing less than 100 genes and with high mitochondrial content. Because counts and detected genes varied across populations, these thresholds were used as a loose global filter and then refined within each population. Doublets were identified with DoubletDetection (v4.2). For all the downstream analyses, the 10,000 most variable genes defined by highly variable function in Scanpy were considered. Cell transcriptomes were embedded into a batch-corrected low-dimensional space using scVI (*71*). Raw counts from the 10,000 most highly variable genes were used to train the scVI model, except for the pseudotime where 2000 were used. The latent space learned from scVI (*71*).was used to compute UMAP embeddings for visualisation and for unsupervised clustering using the Leiden algorithm. Diffusion maps and pseudotime trajectories were generated with PhenoGraph (*72*) and Palantir (*73*), restricted to the spermatogenic lineage and excluding support cells. Cell type markers (fig. S9a) and Wilcoxon rank-sum differential expression across clusters were used for manual annotation of major cell types. Label transfer was additionally performed using the Ernst dataset (*74*). Given the limited sample size, differential expression analysis was performed using a t-test–based approach implemented in sc.tl.rank_genes_groups from the Scanpy framework. All code used for data processing, analysis, and figure generation is available at: https://github.com/xa-lab/Pendas_scRNAseq

### DMC1 SSDS and library preparation

DMC1 single-stranded DNA sequencing (SSDS) was performed essentially as described previously (*75*), with minor modifications. For each of the three biological replicates, testes from two adult littermate mice, one homozygous wild type and one homozygous knock-in, were processed in parallel. Testes were dissociated, crosslinked in 1% paraformaldehyde for 10 min at room temperature, and quenched for 5 min. Cell suspensions were homogenised, filtered through a 70-µm strainer, and sequentially washed in PBS, cell wash buffer 1, and cell wash buffer 2 before lysis. Chromatin was sonicated in the presence of protease inhibitors using 15 cycles of 15 s ON/45 s OFF, and insoluble material was removed by centrifugation. For immunoprecipitation, clarified chromatin was diluted in ChIP buffer and incubated overnight at 4 °C with anti-DMC1 antibody (rabbit; Proteogenix). Immune complexes were captured with Protein G Dynabeads for 2 h at 4 °C, and DNA was eluted, treated with proteinase K, and purified using the MinElute kit (Qiagen). Sequencing libraries were prepared from 14.3 ng immunoprecipitated DNA per sample (*75*) using Illumina TruSeq adapters for sample indexing. Libraries were PCR-amplified, sequenced, and analysed as described previously (see supplementary tableS1 for details of the sequencing depth and peaks calls). DMC1 SSDS data generated in this study have been deposited in the Gene Expression Omnibus (GEO) under accession number **GSE327601** and will be released upon publication.

### Recombinant SIX6OS1C protein expression and purification

Sequences corresponding to regions of human SIX6OS1 were expressed using a pHAT4 vector in Rosetta (DE3) cells, grown in 2xYT media and induced with 0.5 mM IPTG for 16 hours at 25°C. Cells were lysed by sonication in 20 mM Tris pH 8.0, 500 mM KCl and the insoluble fraction pelleted through centrifugation at 40,000 g for 30 minutes at 4°C. The pellet was washed a further time in lysis buffer, and was then resuspended in denaturing buffer 20 mM Tris pH 8.0, 300 mM KCl, 8M urea. Urea used in the purification was freshly deionised by passage over AG 501-X8 (D) resin (Bio-Rad) to prevent protein carbamylation (*39*). The denatured sample was then centrifuged at 41000 rcf for 30 minutes in 18°C and the supernatant was collected. This was purified by Ni-NTA chromatography (Qiagen) using 300mM KCl and 10mM imidazole washes, before being eluted with 200mM imidazole. The eluted material was buffer exchanged (HiPrep 26/10 Desalting Column) into 20 mM Tris pH 8.0, 8M urea, and was purified by anion exchange using HiTrap Q HP (Cytiva) with elution over a KCl gradient. Fractions were separated into pools, and were renatured by overnight dialysis at 4°C in 20 mM Tris pH 8.0, 500 mM KCl, 500 mM L-arginine. Renatured samples were clarified by centrifugation at 40,000 g for 30 minutes at 4°C. The supernatants were then dialysed into 20 mM Tris pH 8.0, 500 mM KCl for at least 4 hours at 4°C, and were again clarified by centrifugation at 40,000 g for 30 minutes at 4°C. The fully soluble material (pool 5) was concentrated using Amicon® Ultra centrifugal filters (Millipore) and stored at -80°C following flash-freezing in liquid nitrogen. Protein samples were analysed by SDS-PAGE with Coomassie staining, and concentrations were determined by UV spectroscopy using a Cary 60 UV spectrophotometer (Agilent) with extinction coefficients and molecular weights calculated by ProtParam (http://web.expasy.org/protparam/).

### Mass Spectrometry sample preparation and analysis

Proteins were separated on gel (NuPAGE Novex 4-12% Bis-Tris gel, Life Technologies, UK), in NuPAGE buffer (MOPS) and visualised using Instant*Blue*^TM^ stain (Merck, UK). The stained gel bands were excised and de-stained with 50mM ammonium bicarbonate (Sigma Aldrich, UK) and 100% (v/v) acetonitrile (Sigma Aldrich, UK) and proteins were digested with trypsin, as previously described (*76*). In brief, proteins were reduced in 10 mM dithiothreitol (Sigma Aldrich, UK) for 30 min at 37°C and alkylated in 55 mM iodoacetamide (Sigma Aldrich, UK) for 20 min at ambient temperature in the dark. They were then digested overnight at 37°C with 13 ng μL-1 trypsin (Pierce, UK). Following digestion, samples were diluted with equal volume of 0.1% TFA and spun onto StageTips as described by (*77*). Peptides were eluted in 40 μL of 80% acetonitrile in 0.1% TFA and concentrated down to 1 μL by vacuum centrifugation (Concentrator 5301, Eppendorf, UK). They were then prepared for LC-MS/MS analysis by diluting them into 6 μL by 0.1% TFA.

LC-MS analyses were performed on an Orbitrap Fusion™ Lumos™ Tribrid™ Mass Spectrometer (Thermo Fisher Scientific, UK) coupled on-line, to an Ultimate 3000 HPLC (Dionex, Thermo Fisher Scientific, UK). Peptides were separated on a 50 cm (2 µm particle size) EASY-Spray column (Thermo Scientific, UK), which was assembled on an EASY-Spray source (Thermo Scientific, UK) and operated constantly at 55°C. Mobile phase A consisted of 0.1% formic acid in LC-MS grade water and mobile phase B consisted of 80% acetonitrile and 0.1% formic acid. Peptides were loaded onto the column at a flow rate of 0.3 μL min^-1^ and eluted at a flow rate of 0.25 μL min^-1^ according to the following gradient: 2 to 40% mobile phase B in 150 min and then to 95% in 11 min. Mobile phase B was retained at 95% for 5 min and returned back to 2% a minute after until the end of the run (190 min).

MS1 scans were recorded at 120,000 resolution (scan range 350-1500 m/z) with an ion target of 4.0e5, and injection time of 50ms. MS2 was performed in the ion trap at a rapid scan mode, with ion target of 2.0E4 and HCD fragmentation with normalised collision energy of 27 (*78*). The isolation window in the quadrupole was 1.4 Thomson. Only ions with charge between 2 and 7 were selected for MS2. Dynamic exclusion was set at 60 s.

The FragPipe software platform (*79*) v22.0 was used to process the raw files and the search was conducted against our in-house protein database with the Uniprot *E.coli* database (July 2017) as a background using the MSFragger search engine on the DDA+ mode. Digestion mode was set to specific with trypsin allowing maximum of two missed cleavages (peptide length 7-50). Carbamidomethylation of cysteine was set as fixed modification and oxidation of methionine was set as variable modification. For all the other parameters the “Default” workflow was followed without deviations. Protein FDR was set at 0.01.

### Protein expression and purification

Sequences corresponding to human RNF212-RNF212B (amino acids 1–154 and 1–136) and HEI10 (full-length and amino acids 1–196) were cloned into pRSF-Duet1 (Novagen®) expression vectors, while the relevant regions of SIX6OS1C were cloned into the pHAT4 vector as described above. The proteins were expressed as TEV-cleavable N-terminal His₆- and MBP-fusion proteins. Constructs were expressed or co-expressed in Rosetta2 (DE3) cells (Novagen®) cultured in Terrific Broth supplemented with 50 µM ZnOAc. Expression was induced with 0.5 mM IPTG for 16 h at 25°C. Cells were lysed by sonication in 50 mM Tris, pH 8.0, 500 mM NaCl, 10% glycerol, 50 µM ZnOAc and 5 mM DTT. Clarified lysates were subjected to amylose (NEB) affinity chromatography followed by HiTrap Q HP (Cytiva) ion-exchange chromatography. For co-expression and co-purification experiments, the resulting protein complexes were further purified by size-exclusion chromatography using a HiLoad 16/600 Superdex 200 pg (Cytiva) column. Protein fractions were concentrated using Amicon® Ultra centrifugal filters (Millipore) with a 10 kDa molecular-weight cutoff, flash-frozen in liquid nitrogen and stored at −80°C. Protein samples were analysed by SDS-PAGE followed by Coomassie staining, and protein concentrations were determined as previously described.

### SIX6OS1c recombinant protein pull-downs with RNF212-RNF212B and HEI10

Pull-down assays were performed using separately purified SIX6OS1C and MBP-fusion proteins corresponding to RNF212-RNF212B or HEI10, following the procedures described above. Purified proteins were mixed at a final concentration of 10 µM in 20 mM Tris, pH 8.0, 150 mM KCl and 5 mM DTT (+/-10% glycerol), and incubated for 1 h at 4°C. The mixtures were subsequently incubated with pre-equilibrated amylose resin (NEB) for a further 1 h at 4°C. The resin was pelleted by centrifugation at 1,000 × g at 4°C, washed five times and analysed by SDS-PAGE followed by Coomassie staining.

### Size-exclusion chromatography multi-angle light scattering (SEC-MALS)

The absolute molecular mass of SIX6OS1C, alone and in complex with RNF212 1-154 and RNF212B 1-136 was determined by size-exclusion chromatography multi-angle light scattering (SEC-MALS). Protein samples at ≥4 mg/ml were loaded onto a Superdex™ 200 Increase 10/300 GL size exclusion chromatography column (Cytiva) at 0.5 ml/min using an ÄKTA™ Pure (Cytiva), in 20 mM Tris pH 8.0, 500 mM KCl for SIX6OS1C alone; and 50mM Tris pH 8.0, 150mM KCl, 2mM DTT, for the samples containing RNF212 and RNF212B. The column outlet was fed into a DAWN® HELEOS™ II MALS detector (Wyatt), followed by an Optilab® T-rEX™ differential refractometer (Wyatt). Light scattering and differential refractive index data were collected and analysed using ASTRA® 6 software (Wyatt). Molecular weights and estimated errors were calculated across eluted peaks by extrapolation from Zimm plots using a dn/dc value of 0.1850 ml/g. SEC-MALS data are presented as differential refractive index (dRI) profiles, with fitted molecular weights (M_W_) plotted across elution peaks.

### Circular dichroism (CD) spectroscopy

Far UV circular dichroism (CD) spectroscopy data were collected on an Applied Photophysics Chirascan VX (Analytical Chemistry Instrumentation Suite, University of Edinburgh). CD spectra were recorded in 10mM Na_2_HPO_4_/ NaH_2_PO_4_ pH 7.5, 500 mM NaF at protein concentrations between 0.3-0.5 mg/ml, using a 0.1 mm pathlength quartz cuvette (Hellma), at 0.2 nm intervals between 260 and 190 nm at 4-94°C. Spectra were averaged across nine accumulations, corrected for buffer signal, smoothed and converted to mean residue ellipticity ([θ]) (x1000 deg.cm^2^.dmol^-1^.residue^-1^). Deconvolution was performed using the BeSTSel server (*80*).

### Electron microscopy

Electron microscopy was performed using a JEOL JEM-1400 Plus transmission electron microscope equipped with a Gatan OneView camera (Structural Biology Core of the Discovery Research Platform for Hidden Cell Biology, University of Edinburgh). Carbon-coated copper grids were glow discharged using a PELCO easiGlow glow discharge system at 25mA for 60 secs. Protein samples at 0.005–3 mg ml^−1^ were applied to the glow discharged grids, followed by negative staining with 2% (weight to volume) uranyl acetate.

### Cryo-electron microscopy

Flash frozen aliquots of SIX6OS1c soluble pool 5 were thawed and clarified by centrifugation 16,000 g for 30 minutes at 4°C. The concentration of the supernatant was measured using an UV spectroscopy using a Cary 60 UV spectrophotometer (Agilent), and the sample was diluted to 1.5 mg/ml. Insoluble material from pool 1-4 was resuspended in 20 mM Tris pH 8.0, 500 mM KCl and diluted to 0.5 mg/ml. R1.2 copper-carbon 300 mesh grids (Quantifoil) were glow discharged using a PELCO easiGlow glow discharge system at 25mA for 90 seconds. A Vitrobot Mark IV System was used to load the diluted supernatant onto grids, blot excess liquid, and plunge freeze loaded grids in liquid ethane. The chamber was kept at 4°C at 100% humidity, with a blotting force of 0 for 3 seconds. Data were collected on a Thermo Fisher Glacios 2 cryo-electron microscope operated at 200 kV and equipped with a Falcon 4i direct electron detector and a Selectris energy filter. Data acquisition was performed using EPU software (Thermo Fisher Scientific). Movies were recorded over 46 frames, with a total exposure of 50.8 e/Å^2^ for soluble pool 5, and over 32 frames with a total exposure of 54.8 e/Å^2^ for insoluble pools 1-4. The spherical aberration of the instrument is 2.7 mm. A defocus range of -0.5 to -2.5 µm was used and the physical pixel size was 0.71 Å/pixel. *CryoSPARC* v4.7.1 (*81*) was used to import micrographs, perform motion correction, perform CTF estimation with *CTFFIND4* (*82*), pick particles, and to generate 2D class averages.

### Protein sequence analysis

SIX6OS1 sequences were aligned and visualised using MUSCLE (*83*) and Jalview (*84*).

## Acknowledgements

We acknowledge as well to Dr JL Barbero, Dr. C Hoog, Dr. Attila Toth, Dr. Jeremy Wang and Dr. Thomas Robert for kindly providing Abs against SYCP1, SYCE1-2, CNTD1, TEX11and HEIP1.We also thank Abby Dernburg and members of her laboratory for open and fruitful discussions. Data, Code, and Materials Availability: All data needed to evaluate the conclusions in the paper are present in the paper and/or the Supplementary Materials. Additional data related to this paper may be requested from the authors. Raw data from the single-cell RNA-seq experiments performed on this paper are available at: https://github.com/xa-lab/ Pendas_scRNAseq. DMC1 SSDS data generated in this study have been deposited in the Gene Expression Omnibus (GEO) under accession number GSE327601.

## Author contributions

Conceptualization: A.M. P., E.L.,

Investigation: All authors

Supervision: A.M.P., O.R.D., E L.,

Writing—original draft: A.M.P., O.R.D., E L., X. S. P., F.P.

Writing—review & editing: A.M.P., O.R.D., E L., X. S. P., F.P.

---

**Figure S1.**
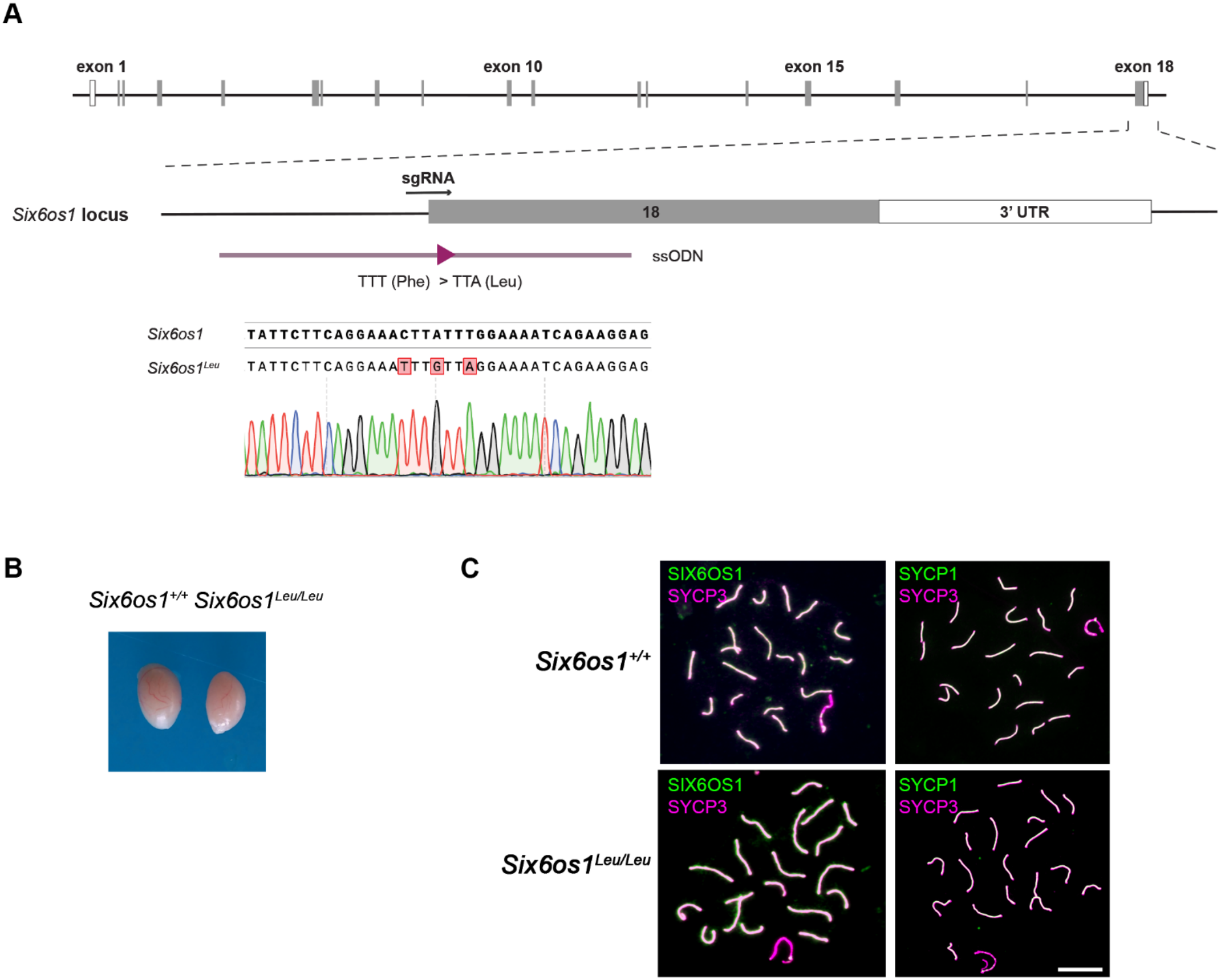
Generation of *Six6os1 p.Phe513Leu* knock-in (*Six6os1^Leu/Leu^*) mice by CRISPR-CAS9. **A**, Schematic representation of the genome editing strategy of the mouse *Six6os1* locus, with the corresponding coding exons (light grey) and non-coding exons (open boxes). sgRNAs are located on intron 17 and exon 18 (see methods). The ssODN aligns to the end of intron 17 and beginning of exon 18, harbouring point mutations that lead to the humanized mutation of Phe513Leu. Chromatograms show the Sanger sequencing of the *Six6os1^Leu^* allele. **B**, Testis from *Six6os1^Leu/Leu^* mice show normal size, comparable to the wild-type. **C**, Double immunolabelling of spermatocyte spreads of SYCP1 or SIX6OS1 (green) and SYCP3 (magenta) in wild-type and *Six6os1^Leu/Leu^* pachytene spermatocytes. SYCP1 and SIX6OS1 localize along the synapsed chromosome axes of the autosomal chromosomes and the PAR of the sex chromosomes in *Six6os1^Leu/Leu^* similar to wild-type. Scale bar, 10 μm. All experiments have been carried out in at least 3 mice and 15 cells per mouse.

**Figure S2.**
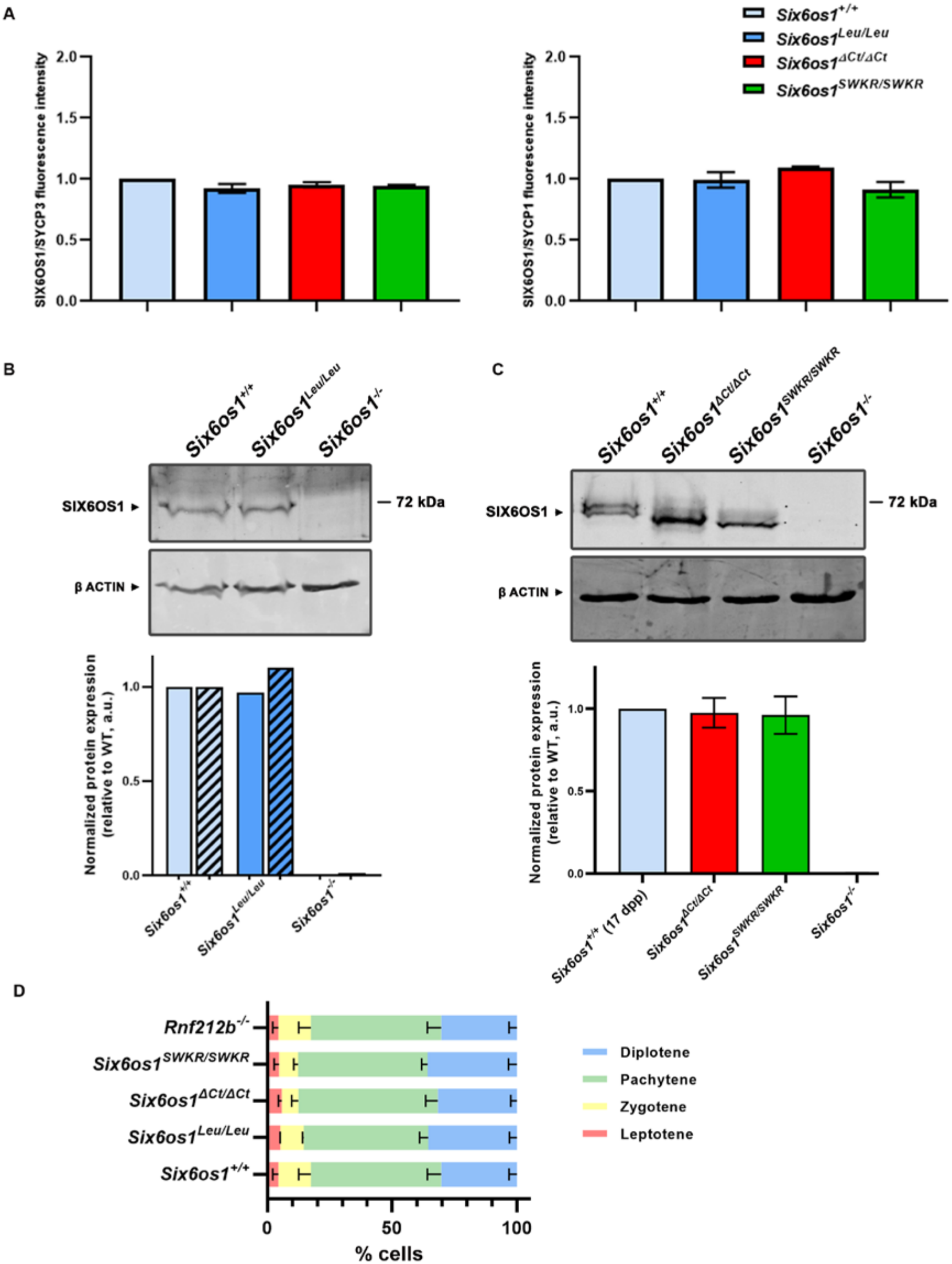
SIX6OS1 expression and meiotic progression in *Six6os1^Leu/Leu^*, *Six6os1^ΔCt/ΔCt^ and Six6os1^SWKR/SWKR^* spermatocytes. **A**, Quantification of SIX6OS1 fluorescence intensity relative to SYCP3 (left) and SYCP1 (right) in pachytene cells. Fluorescence intensity values were normalized to those of wild-type cells, which were assigned a value of 1. Data were obtained from 3 mice per genotype, with at least 20 cells analyzed per mouse. **B**, Representative western blot analysis of SIX6OS1 expression in testis extracts from mice of the indicated genotypes. The graph below shows SIX6OS1 protein levels normalized to actin expression. Bars without fill and hatched bars represent experiments 1 and 2, respectively. The two experiments represent independent biological replicates (n = 2 mice per genotype). **C**, Representative western blot analysis of SIX6OS1 expression in testis extracts from mice of the indicated genotypes. The graph below shows SIX6OS1 protein levels normalized to actin expression. A total of 3 mice per genotype were analyzed. **D**, Quantification of the percentage of cells at each stage of meiotic prophase I in mice of the indicated genotypes. Data were obtained from 3 mice per genotype, with at least 90 cells analyzed per mouse. See staging criteria in Methods section.

**Figure S3.**
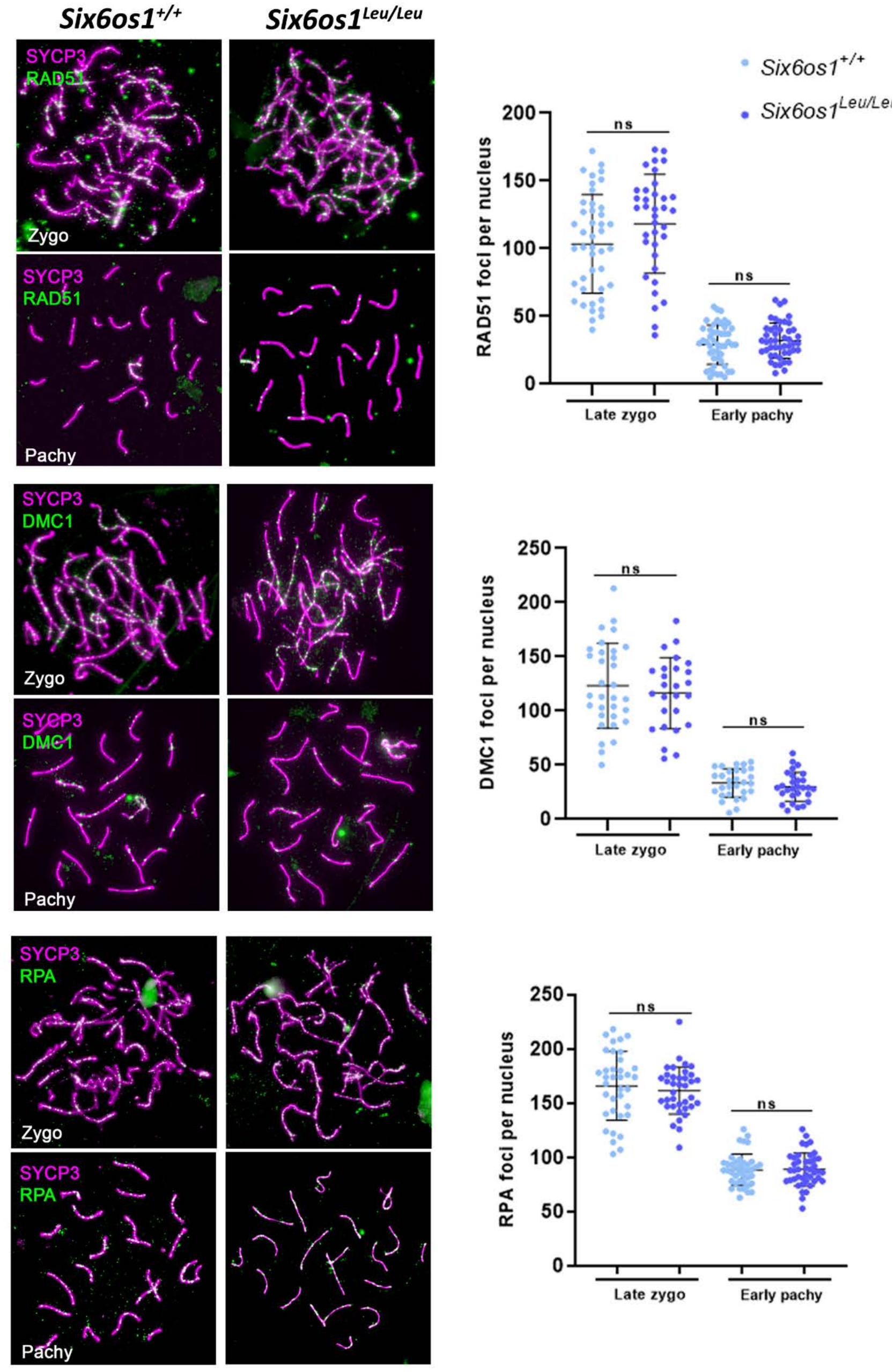
Quantification of RAD51, DMC1, and RPA foci in *Six6os1^Leu/Leu^* and *Six6os1^+/+^* spermatocytes. Representative immunofluorescence images (left) and quantification graphs (right) showing the distribution of RAD51, DMC1, and RPA foci in late zygotene and early pachytene cells from mice of the indicated genotypes. No statistically significant differences were detected between genotypes for any of the analyzed markers. Data were obtained from 3 mice per genotype, with at least 10 cells analyzed per meiotic stage per mouse. See staging criteria in Methods section.

**Figure S4.**
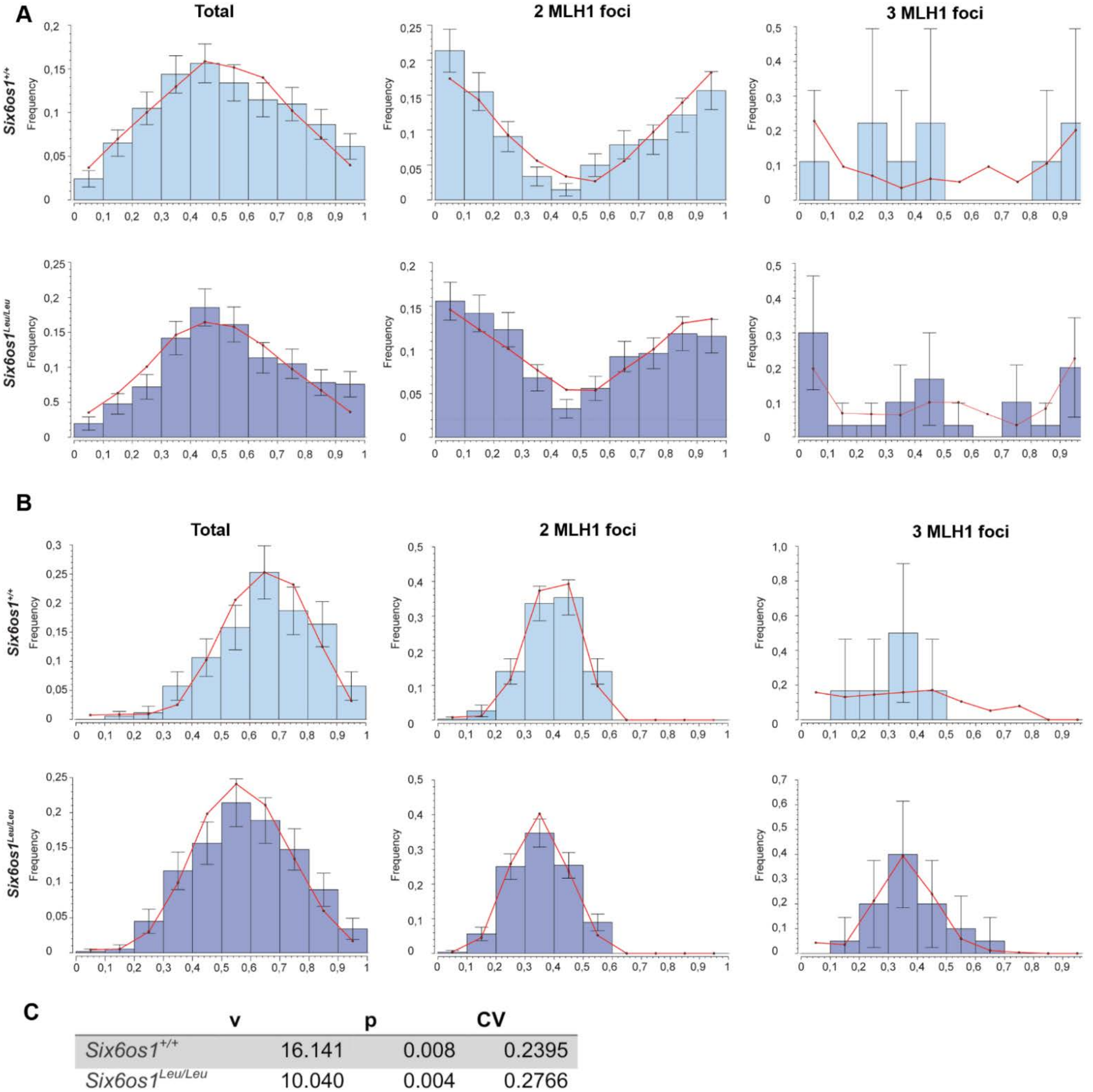
Distribution of the distance between adjacent MLH1 foci in the AEs. **A**, Distribution of MLH1 foci along autosomal SCs according to the total number of MLH1 foci present on each autosome (one, two or three) in *Six6os1^+/+^* and *Six6os1^Leu/Leu^* pachytene spermatocytes. Positions are expressed relative to SC length. **B**, Distribution of the distances between adjacent MLH1 foci in autosomal SCs from *Six6os1^+/+^* and *Six6os1^Leu/Leu^* spermatocytes. The left panels show inter-focus distances pooled across all autosomes containing two or more MLH1 foci. The middle and right panels show inter-focus distances for autosomes carrying two or three MLH1 foci, respectively. Distances were normalized to SC length and are therefore expressed as relative positions along the chromosome axis. Bars show the observed distributions, with error bars indicating 95% confidence intervals; red curves show the corresponding distributions predicted by the gamma interference model. **C**, Crossover interference parameters obtained from the gamma interference model. ν is the shape parameter describing interference strength, with ν = 1 corresponding to the absence of interference. In the two-pathway models, p represents the estimated proportion of MLH1-marked sites assigned to the non-interfering pathway; p = 0 therefore indicates no contribution from the non-interfering pathway. CV indicates the coefficient of variation of inter CO distances, where CV = 1 means no interference and CV<1 stronger interference. Data were obtained from 3 independent mice per genotype, with at least 35 pachytene spermatocytes analysed per mouse.

**Figure S5.**
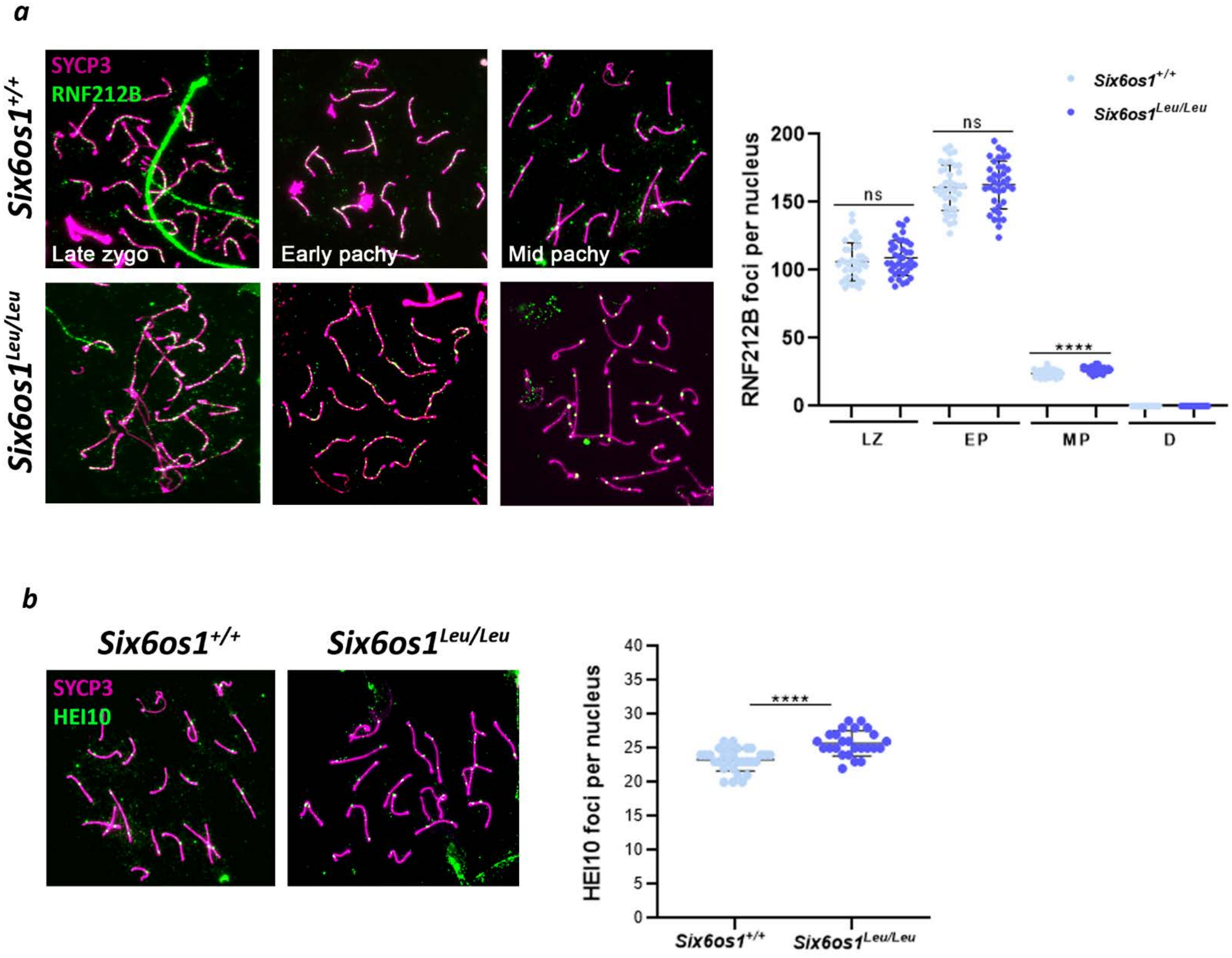
Increased RNF212B and HEI10 foci at mid-pachytene in *Six6os1^Leu/Leu^* mice. **A**, Representative immunofluorescence images (left) and quantification graphs (right) showing RNF212B foci in spermatocytes at different stages of meiotic prophase I. A significant increase in the number of foci was observed in *Six6os1^Leu/Leu^* mice at mid-pachytene, whereas no significant differences were detected at the other stages analyzed. **B**, Representative immunofluorescence images (left) and quantification graph (right) showing HEI10 foci in pachytene cells from mice of the indicated genotypes. A statistically significant difference in HEI10 foci number was observed between genotypes. Two-tailed Welch’s t-test analysis: ****p<0.0001. Bar in all panels, 10 μm. All experiments have been carried out in at least 3 mice and 12 cells per meiotic stage per mouse. See staging criteria in Methods section.

**Figure S6.**
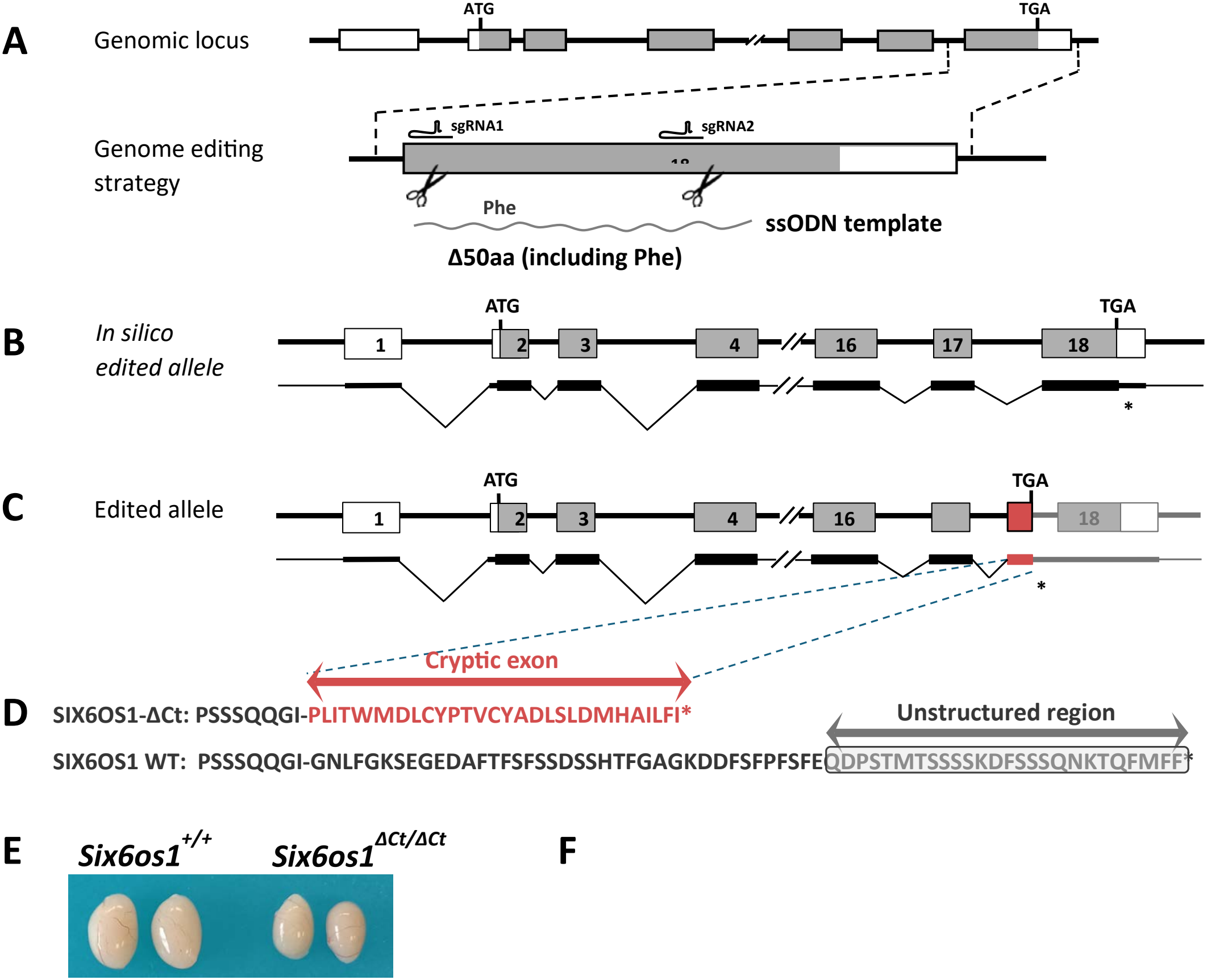
Generation of *Six6os1^ΔCt/ΔCt^* by CRISPR-CAS9. **A**, Schematic representation of the genome editing strategy of the mouse *Six6os1* locus, with the corresponding coding exons (light grey) and non-coding exons (open boxes). sgRNAs are located in exon 18 (see methods). **B,** Schematic representation of the expected *in silico* predicted edited allele harbouring the 150 bp in frame deletion of exon 18 (50 residues). **C,** Schematic representation of the real transcript identified by RT-PCR sequencing of the *Six6os1* ORF in the edited delta allele represented in b. The novel cryptic exon located in intron 17 is represented with a red box and a red double headed arrow (magnified) whereas the new corresponding STOP coding is also indicated. **D,** Amino-acid sequence alignment of the translated cryptic exon generated by RT-PCR (see methods) and the resulting new one that replaces the normal C-terminal segment encoded by exon 18 with a novel C-terminal tail (*Six6os1^ΔCt/ΔCt^*). The resulting truncated SIX6OS1 protein contains 28 ectopic residues (represented in red) in place of the natural C-terminus of 65 residues (WT), which encompasses the unstructured region of the C-terminus of the protein (indicated by a double head arrow). **E,** Representative image of testes from *Six6os1^ΔCt/ΔCt^* mice compared with WT littermates, illustrating the difference in testis size. **F,** PCR amplification of tail genomic DNA from three littermate progeny of *Six6os1^+/ΔCt^* heterozygote cross. The three genotypes (WT, ΔCt and heterozygous) were identified using primers SIX6_deltaC_S and SIX6_deltaC_AS.

**Figure S7.**
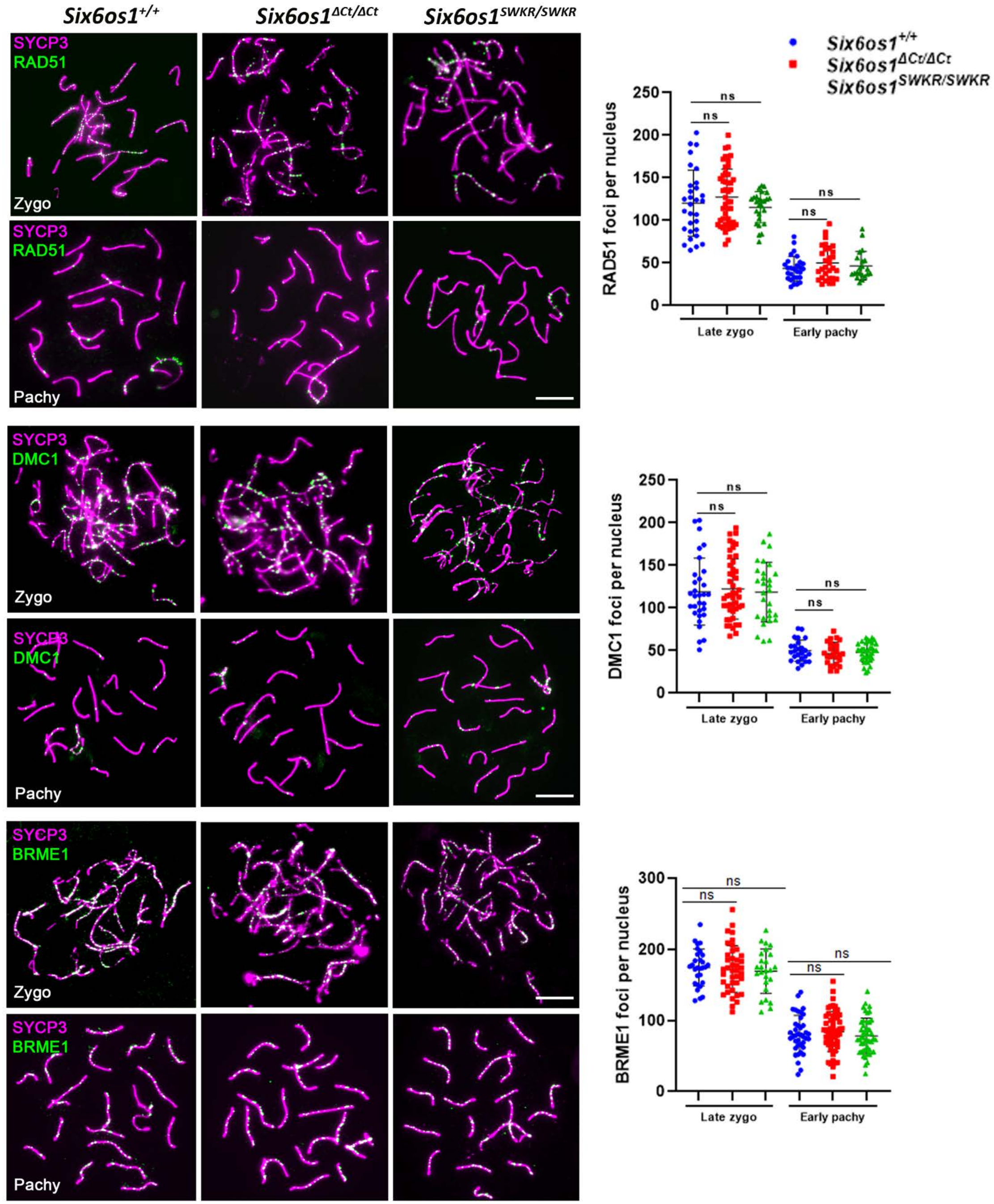
Quantification of RAD51, DMC1, and BRME1 foci in *Six6os1^ΔCt/ΔCt^, Six6os1^SWKR/SWKR^* and *Six6os1^+/+^* spermatocytes. Representative immunofluorescence images (left) and quantification graphs (right) showing the distribution of RAD51, DMC1, and BRME1 foci in late zygotene and early pachytene cells from mice of the indicated genotypes. No statistically significant differences were detected between genotypes for any of the analyzed markers (Two-tailed Welch’s t-test analysis). Data were obtained from 3 mice per genotype, with at least 15 cells analyzed per meiotic stage per mouse. See staging criteria in Methods section.

**Figure S8.**
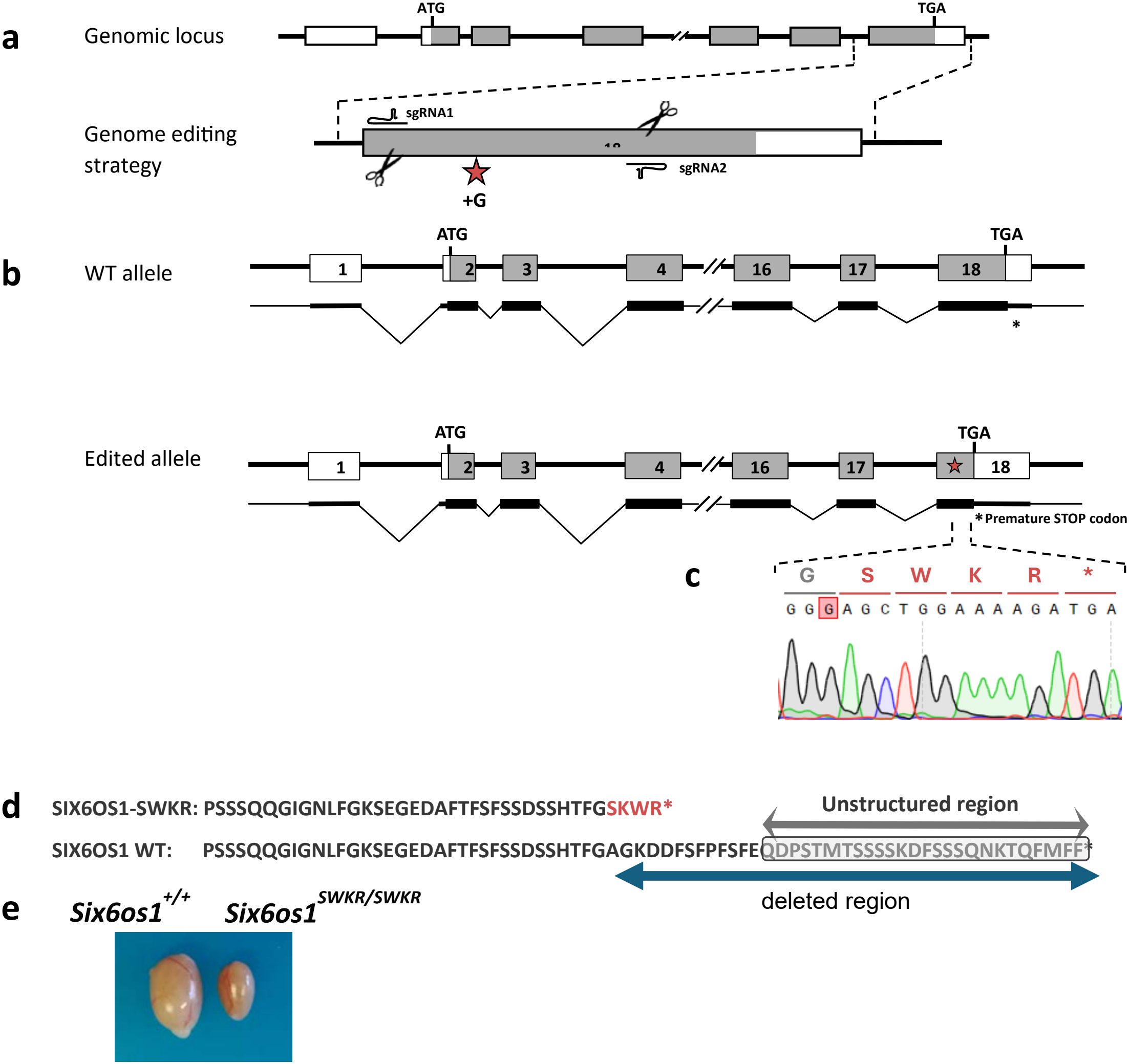
Generation of *Six6os1^SWKR/SWKR^* by CRISPR-CAS9. **A**, Schematic representation of the genome editing strategy of the mouse *Six6os1* locus, with the corresponding codon exons (light grey) and non-coding exons (open boxes). sgRNAs are located in exon 18 (see methods). **B,** Schematic representation of the wild-type locus (WT) and the resulting edited allele harbouring the G insertion (red star) at position 1,605, causing a frameshift which leads to a new C-terminal tail (SWKR) and a premature STOP codon that is predicted to eliminate the unstructured region of the C-terminus of the protein. **C,** Nucleotide sequence of the guanine insertion region and the premature STOP codon, derived from PCR amplification of genomic DNA from a *Six6os1^SWKR/SWKR^* mouse using primers SIX6_deltaC_S_New and SIX6_deltaC_AS. **D,** Sequence alignment of the *Six6os1^SWKR/SWKR^* and wild-type alleles generated by RT-PCR (see methods). The frameshift generates an ectopic SWKR C-terminal tail followed by a premature termination codon (represented in red), resulting in loss of the conserved C-terminal IDR (indicated by a double head arrow). **E,** Representative image of testes from *Six6os1^SWKR/SWKR^* mice compared with WT littermates, illustrating the difference in testis size Testis size of *Six6os1^SWKR/SWKR^* mouse.

**Figure S9.**
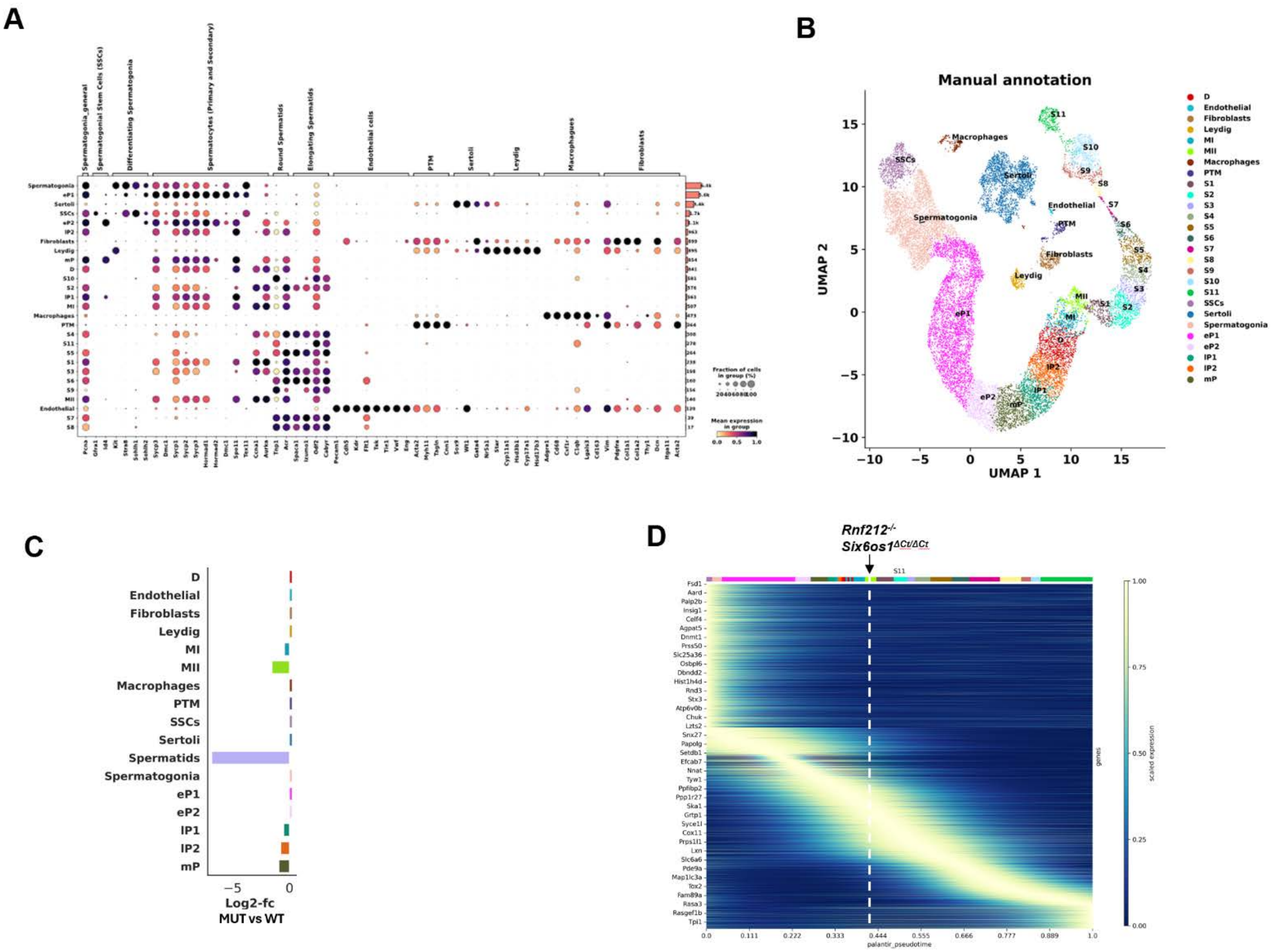
Single-cell transcriptomic profiling reveals altered spermatogenic progression in mutant testes. **A**, Dot plot showing the expression of canonical marker genes used to annotate transcriptionally defined clusters and major testicular cell populations in the integrated scRNA-seq dataset. Rows correspond to clusters/cell populations and columns to marker genes. Dot size indicates the fraction of cells within each cluster expressing the corresponding gene, and color indicates mean scaled expression. **B,** UMAP projection of the integrated scRNA-seq dataset colored according to the assigned cell-type annotation. **C,** Relative changes in cell-type abundance in mutant samples compared with WT, expressed as log2 fold change. The strongest depletion is observed in post-meiotic spermatid populations. **D,** Gene-expression dynamics along the inferred spermatogenic pseudotime trajectory. Genes were selected and ordered in an unsupervised manner according to their expression patterns across pseudotime. The dashed line marks the approximate region of the trajectory at which mutant and WT cellular distributions begin to diverge markedly, corresponding to the stage at which progression toward later spermatogenic populations becomes strongly reduced in the mutant samples.

**Figure S10.**
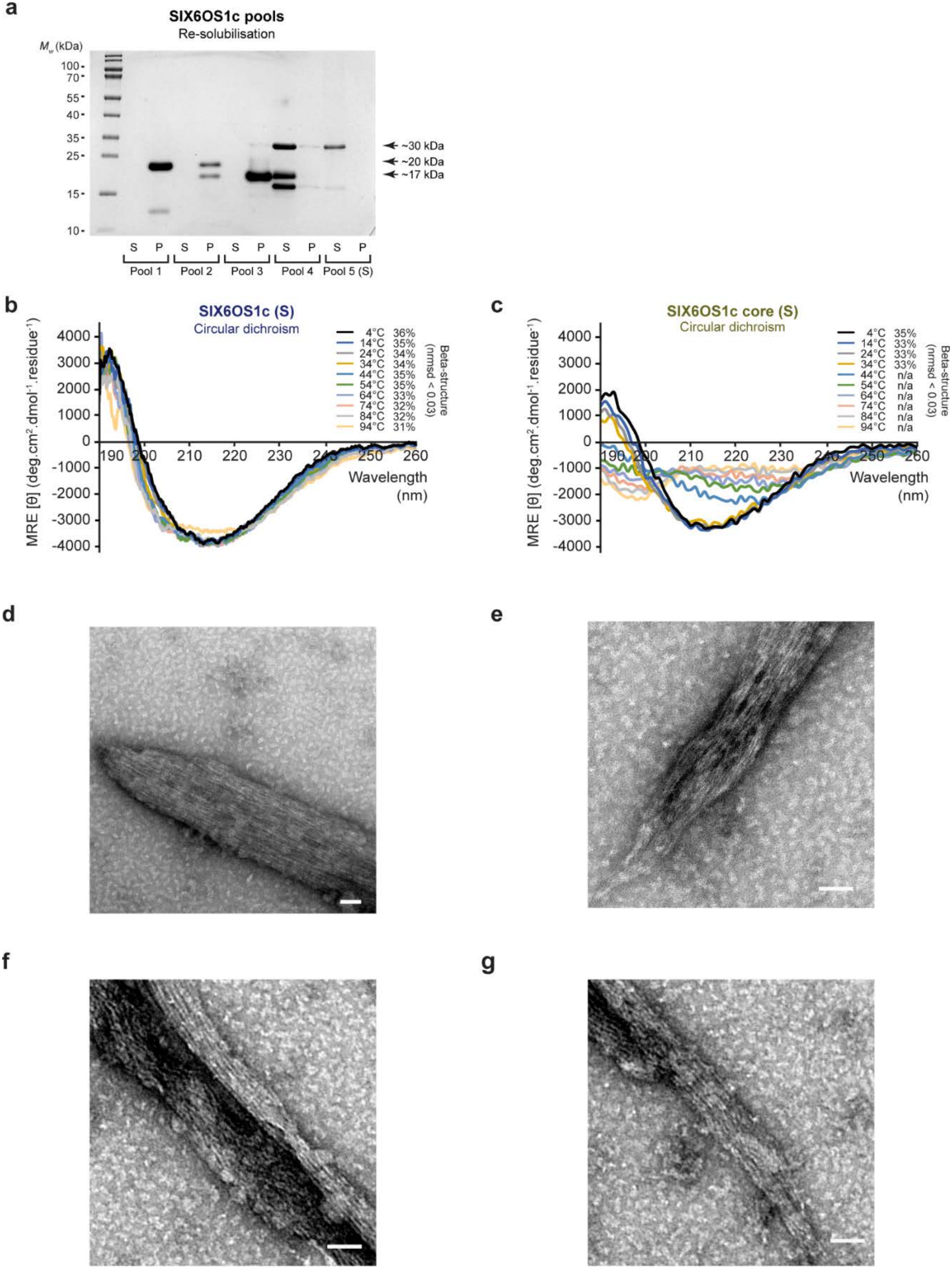
SIX6OS1c forms β-assemblies *in vitro*. **A**, SDS-PAGE of SIX6OS1c pools purified under denaturing conditions, following re-solubilisation in buffer containing 500 mM L-Arginine followed by soluble conditions (20 mM Tris pH 8.0, 500 mM KCl, 2 mM DTT). For each pool, the pellets (P) and supernatants (S) are shown. **B-C,** Circular dichroism (CD) analysis of (**B**) SIX6OS1c (S) and (**C**) SIX6OS1c core (S). Far UV CD spectra recorded between 260 nm and 190 nm, at temperatures between 4-94°C, in mean residue ellipticity, MRE ([θ]) (deg.cm^2^.dmol^−1^.residue^−1^). Data were deconvoluted using the BeStSel server, determining the β-sheet content indicated for each sample (indicated when normalised r.m.s. deviation < 0.03; otherwise, n/a indicates that deconvolution was unreliable). **D-G** Electron micrographs (negatively-stained) of the insoluble fraction of SIX6OS1c (S) wild-type, demonstrating the formation of higher-order assemblies that contain internal fibrillar structure. Scale bars, 50 nm.

**Figure S11.**
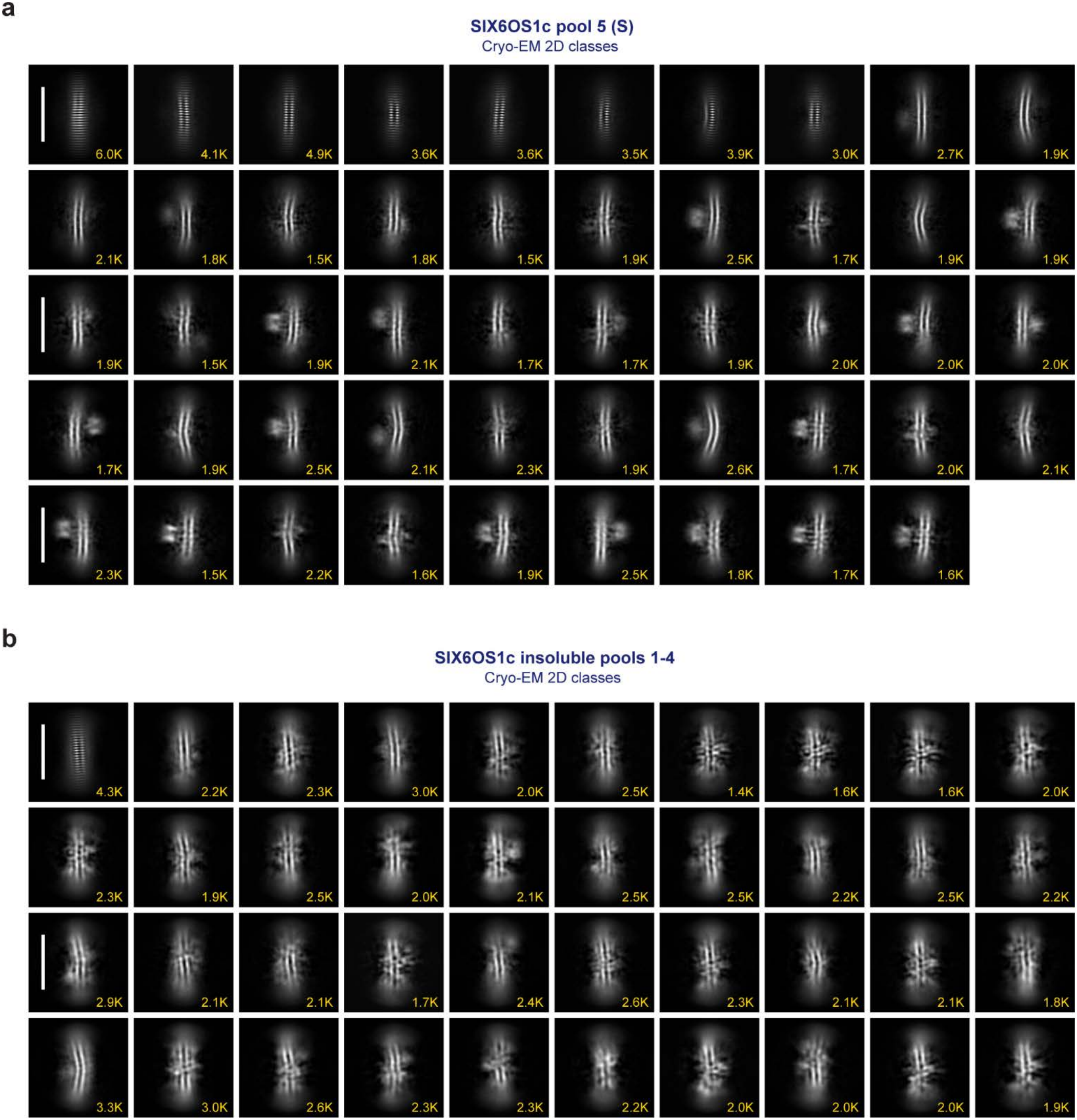
SIX6OS1c cross-β fibrillar structures *in vitro*. (**A-B**) Cryo-EM reference-free 2D class averages of (**A**) soluble pool 5 fraction SIX6OS1c (S) and (**B**) insoluble pools 1-4 of SIX6OS1c following resuspension. In both cases, 4.8 Å striations indicate the presence of cross-β fibril structures. All 2D classes are shown here, corresponding to (**A**) 112,192 particles of SIX6OS1c (S), for which selected classes are shown in Figure 6f, and (**B**) 91,520 particles of insoluble pools 1-4 of SIX6OS1c. Numbers indicate particles per class (K, thousands). Scale bars, 100 Å.

**Figure S12.**
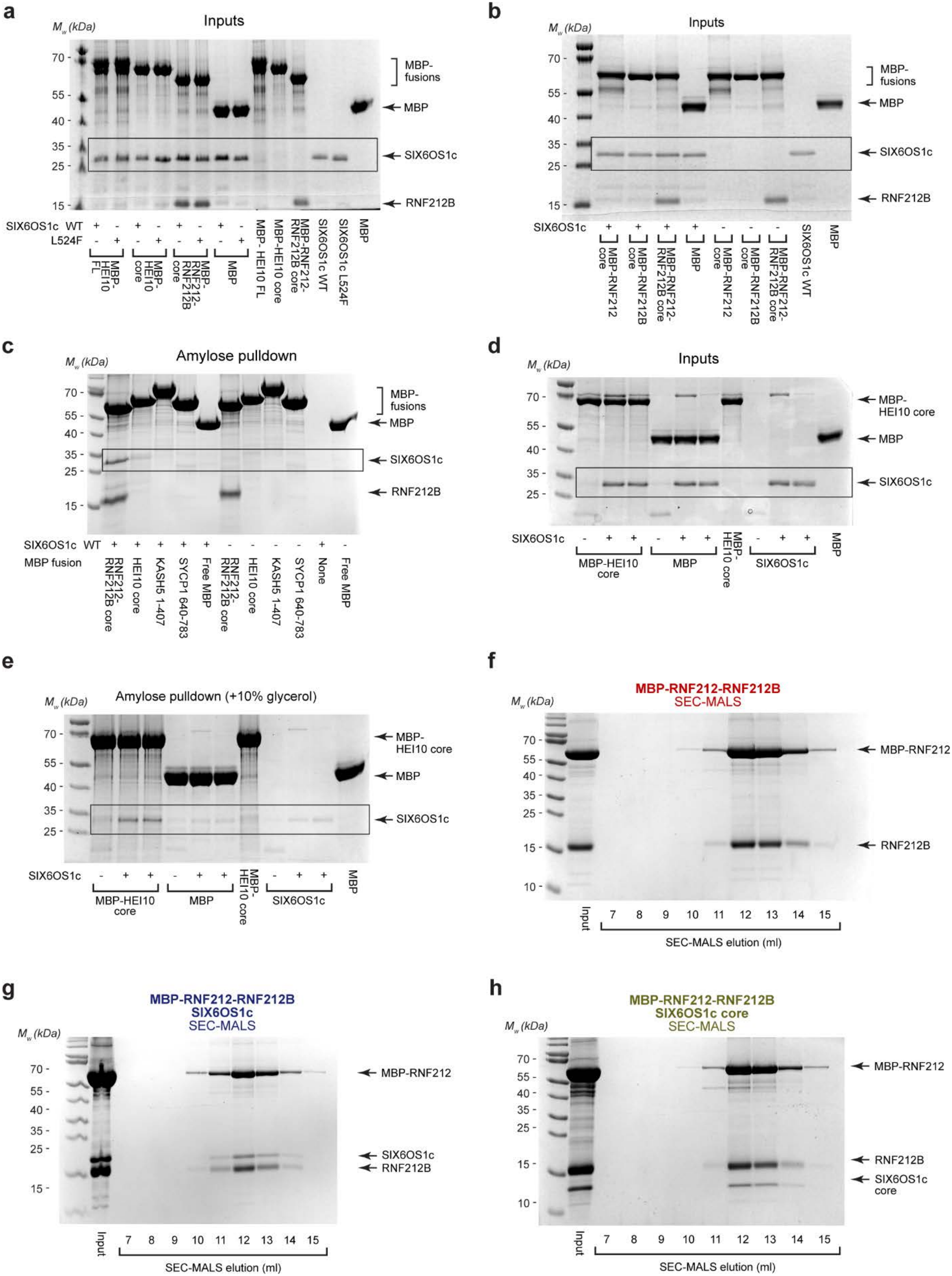
SIX6OS1 binds directly to RNF212-RNF212B. **A-B**, Input gels corresponding to the amylose pull-downs shown in Fig. 7A,B. **C,** Amylose pull-downs of SIX6OS1c (S) following incubation with MBP-fusions of RNF212-RNF212B core, HEI10 core, unrelated proteins KASH5 (1–407) and SYCP1 (640–783), and free MBP. **D-E**, Amylose pull-downs using fractions from the SIX6OS1c (S) purification in which the 30 kDa SIX6OS1c species was present (+) or absent (-), with MBP-HEI10 core and free MBP, in binding conditions supplemented with 10% glycerol. The (**D)** input gels and (**E)** amylose pulldowns are shown. **F-H,** SDS-PAGE of elution fractions of SEC-MALS analysis of co-expressed and co-purified complexes of (**F)** MBP-RNF212-RNF212B core alone and with (**G)** SIX6OS1c and (**H**) SIX6OS1c core, corresponding to SEC-MALS profiles shown in Figure 7D.

**Figure S13.**
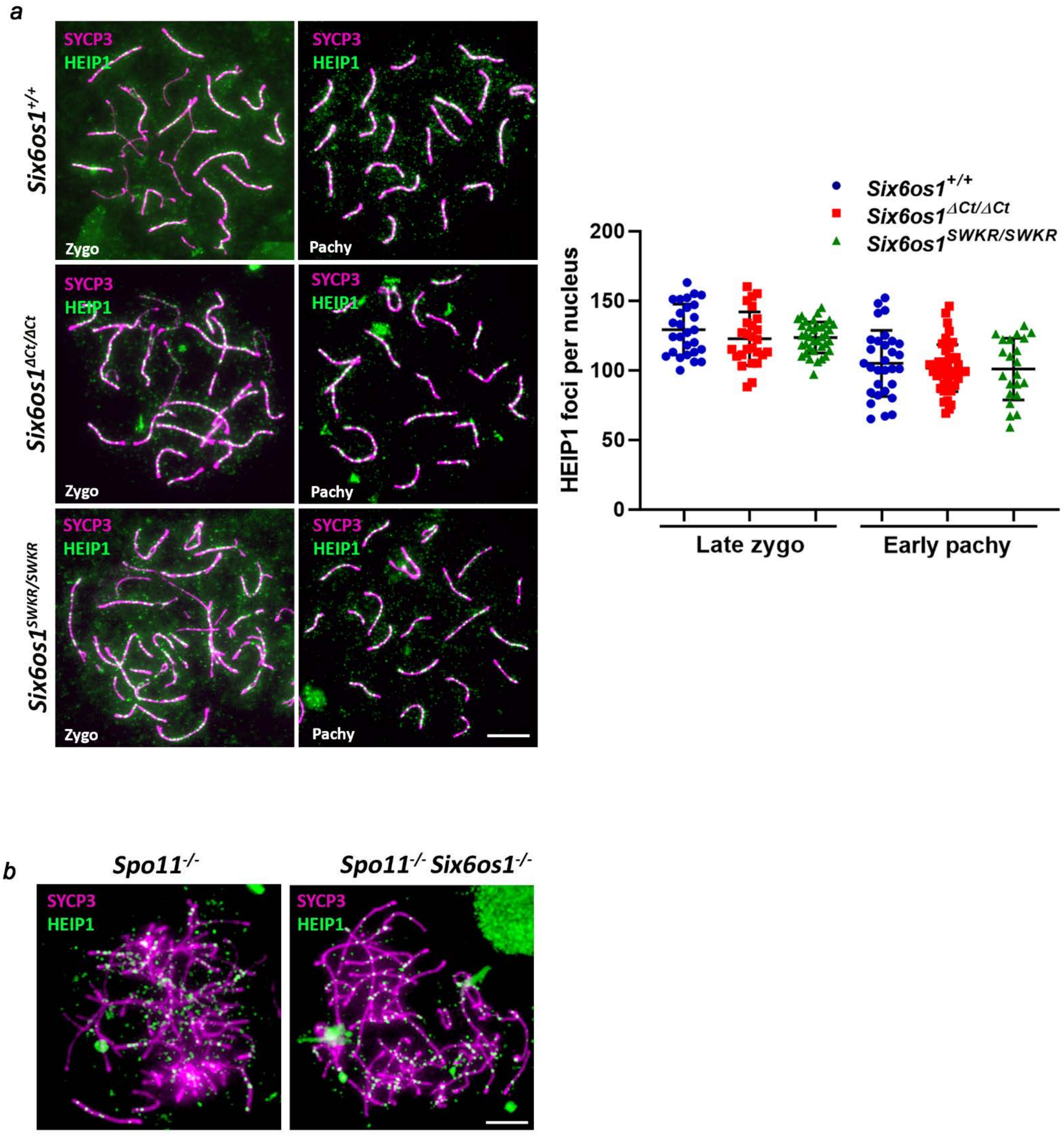
HEIP1 axis localisation is preserved in the absence of SIX6OS1. **A**, Co-labelling of SYCP3 and HEIP1 in *Six6os1^+/+^, Six6os1^ΔCt/ΔCt^* and *Six6os1^SWKR/SWKR^* late-zygotene and early-pachytene spermatocytes. Numerous HEIP1 foci are detected along both unsynapsed and synapsed chromosome axes in wild-type cells, as well as in both *Six6os1* mutant genotypes. Quantification of HEIP1 foci is shown in the right panel. No statistically significant differences were detected between genotypes (Two-tailed Welch’s t-test analysis). **B,** Double immunolabeling of SYCP3 and HEIP1 in *Spo11^-/-^* and double *Spo11^-/-^*; *Six6os1^-/-^* spermatocyte mutants. HEIP1 foci appear at pachytene-like spermatocytes. Data were obtained from 3 mice per genotype, with at least 15 cells analyzed per meiotic stage per mouse. See staging criteria in Methods section.

**Table S1.** Sequencing depth, enrichment and peak calls for each DMC1-SSDS library. For each animal, the table gives the number of uniquely mapped ssDNA-derived fragments (both mates with mapping quality ≥ 30; millions), the percentage of these fragments in DSB hotspots, and the number of peaks called. Libraries differed in depth and in enrichment hotspots independently of genotype. KI, S*ix6os1^Leu/Leu^*; WT, wild type.

| **Library** | **ssDNA fragments (M)** | **FRiP** | **Hotspots** |
|---|---|---|---|
| KI_rep1 | 59.1 | 30.2% | 14,538 |
| KI_rep2 | 26.3 | 20.6% | 14,642 |
| KI_rep3 | 11.1 | 10.5% | 8,050 |
| WT_rep1 | 38.3 | 7.8% | 4,948 |
| WT_rep2 | 26.8 | 19.4% | 8,669 |
| WT_rep3 | 7.8 | 7.5% | 4,455 |

